# Control-supported structural-functional annotation of human CWH43 D3/core nominates a membrane-associated module for functional validation

**DOI:** 10.64898/2026.12.23.776530

**Authors:** Jing Wang, Yue Liu, Zheng Wei, Zhihan Yan, Yu Cheng, Haowei Cao, Dejun Yang

**Author notes:** These authors contributed equally: Jing Wang, Yue Liu, and Zheng Wei.

## Abstract

**Background:** CWH43 has repeatedly entered the genetic landscape of normal pressure hydrocephalus, including idiopathic normal pressure hydrocephalus, but the native mammalian function of CWH43 remains incompletely defined. Yeast Cwh43 biology and mammalian GPI-anchor remodeling studies provide a membrane and lipid-remodeling context, whereas direct mammalian functional equivalence, topology, substrate identity, and mechanism remain unresolved.

**Approach:** We developed a human-centered structural-functional annotation framework for the CWH43 D3/core region. The workflow integrated coordinate-locked sequence and structure definition, Foldseek structural-neighborhood discovery, DALI and pairwise structural-comparison analyses, internal non-D3 controls, external unrelated controls, rat/mouse D3/core robustness controls, annotation-unit hierarchy testing, membrane-topology prediction, conservation analysis, pocket/cavity prediction, comparator-reference projection, and validation-roadmap construction.

**Results:** Foldseek recovered expected CWH43 family-context hits and nominated recurrent non-obvious structural-neighborhood comparators enriched for phosphodiesterase/TDP2/NOCT-like, EEP-family / ENPP-related, and SMPD/nSMase-like contexts. Orthogonal pairwise structural comparisons supported a D3/core-centered signal: human D3/core exceeded the working by-query TM-score threshold of 0.5 across all six representative comparators (mean TM-score, 0.659), whereas internal non-D3 CWH43 controls and external unrelated controls showed no threshold-positive comparisons (0/18 and 0/48, respectively). Rat and mouse D3/core comparisons retained the six-comparator profile (12/12 threshold-positive comparisons), supporting mammalian D3/core-level robustness. Pfam/core concentrated the signal within a nested interval (mean TM-score, 0.830), whereas retained-side and deleted-side residue-533 fragments preserved partial structural support without replacing the intact D3/core context. Topology context, full-length CWH43 ConSurf conservation, pocket/cavity prediction, and comparator-reference projection converged on an E466-neighborhood candidate surface within human D3/core.

**Conclusions:** These analyses nominate human CWH43 D3/core as a control-supported, membrane-associated structural-functional module for validation. The residue-533 truncation is best interpreted as a boundary-partitioning event that removes conserved deleted-side and C-terminal candidate regions while leaving retained-side elements upstream of the truncation. The framework prioritizes testable models involving lipid/GPI-anchor-related membrane homeostasis, context-restricted catalytic-like potential, and non-catalytic membrane coordination, while leaving biochemical mechanism, clinical classification, and therapeutic utility unresolved.

## Introduction

Normal pressure hydrocephalus (NPH), including idiopathic normal pressure hydrocephalus (iNPH), is a clinically important and potentially treatable neurological disorder, but its molecular basis remains incompletely understood. Clinical guidelines and contemporary reviews have refined diagnostic and management frameworks, while genetic and molecular pathophysiology studies increasingly suggest that disease susceptibility, ventricular enlargement, symptom heterogeneity, and treatment responsiveness are shaped by multiple biological processes rather than a single mechanism [1–5]. Genetic and cohort-based studies have repeatedly brought CWH43 into the NPH/iNPH genetic landscape, while also indicating population- and cohort-dependent boundaries in its prevalence and interpretation [6–9]. These observations create a need for mechanistically cautious functional annotation: CWH43 biology must be interpreted in a way that preserves disease relevance without prematurely assigning deterministic causality, clinical pathogenicity, or a completed mammalian mechanism.

The clearest biological context for CWH43 comes from yeast, where Cwh43 has been implicated in glycosylphosphatidylinositol (GPI)-anchor lipid remodeling, ceramide incorporation, GPI-anchored protein maturation, and membrane-associated sorting or trafficking processes [11–17]. Mammalian GPI-anchor remodeling and PGAP-family biology further connect lipid remodeling, ER-to-Golgi transport, raft association, and cell-surface protein homeostasis to membrane-protein function [18–24]. However, mammalian CWH43, also annotated as PGAP2-interacting protein in some resources, remains much less functionally resolved than canonical PGAP enzymes [18,25]. Thus, yeast and GPI-anchor biology provide a strong membrane-biological framework, but they do not directly define native mammalian CWH43 function. Despite this rich biological context, the structural-functional organization of mammalian CWH43 D3/core has not been systematically tested in a human-centered, control-supported framework.

This gap creates a functional-equivalence problem. Evolutionary relatedness, pathway proximity, heterologous compatibility, and predicted structural similarity all support biological plausibility, but they are insufficient to define mammalian substrate identity, catalytic activity, compartment-specific function, disease mechanism, or clinical utility. For CWH43, the central challenge is therefore to organize heterogeneous evidence into a bounded and testable annotation framework that distinguishes family-context plausibility from direct functional evidence, structural-neighborhood similarity from biochemical mechanism, and variant or disease relevance from clinical pathogenicity.

Prior structure-guided analysis of the disease-associated residue-533 truncation proposed that this variant should be interpreted not merely as removal of a terminal tail, but as internal disruption of a conserved C-terminal module [10]. Building on this residue-533 structural anchor, the present study treats the human CWH43 D3/core region as the primary annotation context and considers Pfam/core as a signal-enriched nested interval within the broader D3/core hierarchy. This human-centered coordinate framework allows variant landmarks, cross-species alignment, structural-neighborhood evidence, topology constraints, candidate-surface projection, and validation priorities to be interpreted within a shared reference system.

Structural-neighborhood analysis provides a way to prioritize functional hypotheses for incompletely characterized proteins when direct biochemical evidence is limited. Predicted-structure resources, structure-search tools, pairwise structural-alignment metrics, conservation analysis, topology prediction, and pocket or cavity prediction can identify candidate regions for experimental testing [26–47]. In this setting, fold-level similarity is used for hypothesis generation and prioritization, not as direct evidence of enzymatic activity, ligand binding, substrate specificity, active-site identity, druggability, clinical pathogenicity, or a completed mammalian mechanism.

Here, we developed a human-centered, evidence-layered structural-functional annotation framework for the CWH43 D3/core module. The central aim was to determine whether human D3/core carries a reproducible, control-supported structural-neighborhood signal that can be converted into experimentally testable functional hypotheses. We first define a coordinate-locked human D3/core reference system, then use Foldseek to separate expected family-context recovery from non-obvious structural-neighborhood comparator nomination. We next test the resulting signal using orthogonal structural-comparison and control analyses, define intact D3/core as a boundary-containing annotation context while retaining Pfam/core as a signal-enriched nested support layer, nominate topology-aware candidate surface regions, and organize the evidence into experimentally discriminating validation priorities.

## Results

### Human-centered coordinate framework defines the CWH43 D3/core annotation target

We first established a human-centered coordinate framework for CWH43 functional annotation that connects clinical relevance, recurrent genetic evidence, and unresolved mammalian biology to an evidence-layered D3/core analysis. Because mammalian CWH43 function remains incompletely characterized and direct cross-species functional equivalence cannot be assumed, we used human CWH43 as the primary coordinate reference and organized subsequent analyses around its C-terminal D3/core region.

Within the canonical 699-aa human CWH43 sequence, the D3/core region was treated as the broader boundary-containing annotation context, while the narrower Pfam/core interval was retained as a signal-enriched nested core. This coordinate framework allowed key landmarks, including E466, A469, M474, E526, I527, L533, Y581, A626, and K696, to be interpreted within a shared human reference system. The framework was designed to support reproducible structural-neighborhood analysis, topology-aware candidate-surface projection, and validation prioritization, rather than to assign a completed mammalian biochemical mechanism.

We then organized the study into a sequential evidence-chain architecture. The workflow first defines the human-centered D3/core target, then evaluates Foldseek-based expected recovery and comparator nomination, tests the resulting structural-neighborhood signal using orthogonal structural approaches, assesses intact-unit robustness, projects candidate surfaces in a topology-aware context, and finally converts the evidence layers into an integrated structural-functional interpretation and experimentally discriminating validation roadmap. This design supports functional prioritization while keeping mechanism, topology, and clinical implications as validation questions. Expanded coordinate, nested-unit, topology-consensus, and provenance support is provided in Supplementary Fig. S1.

### Foldseek identifies family-context recovery and non-obvious structural-neighborhood hits for CWH43 D3/core

We next used Foldseek to evaluate whether the human CWH43 D3/core query recovered the expected family-context landscape and whether it also nominated non-obvious structural-neighborhood comparators. The expected hit class included rat and mouse Cwh43, broader metazoan homologs, yeast or fungal Cwh43-related proteins, and partial-domain or local family/domain hits. Representative mammalian hits showed high sequence identity across the full D3/core query, whereas yeast and fungal Cwh43-related hits retained high query coverage despite lower sequence identity. This expected recovery served as a positive-control-like validity check for the D3/core Foldseek query and supported the biological coherence of the search strategy, but it did not establish native mammalian functional equivalence.

Beyond expected homolog recovery, Foldseek nominated a broader set of non-obvious structural-neighborhood hits. In the PDB100 top-50 output, 31 of 50 hits were phosphodiesterase/TDP2/NOCT-like, 7 were EEP-family, 5 were nSMase/sphingomyelinase-like, 2 were generic hydrolase/phosphatase/phospholipase-like, and 5 were other or uncurated hits. In the PDB100 top-100 output, the corresponding categories included 32 phosphodiesterase/TDP2/NOCT-like hits, 8 EEP-family hits, 8 nSMase/sphingomyelinase-like hits, 11 generic hydrolase/phosphatase/phospholipase-like hits, and 41 other or uncurated hits. AFDB-SwissProt top-ranked outputs showed a related but broader pattern, including phosphodiesterase/TDP2/NOCT-like, nSMase/sphingomyelinase-like, CWH43/PGAP2IP homolog, generic hydrolase/phosphatase/phospholipase-like, uncharacterized or unknown, and other or uncurated categories.

Representative comparator classes included SMPD/sphingomyelinase-related structures, NOCT-like structures, TDP2-like structures, and EEP-family / ENPP-related phosphodiesterase context, together with additional top-ranked non-homolog hits retained as lower-priority or boundary comparators. These outputs were interpreted as first-pass structural-neighborhood nominations rather than functional assignments. Thus, Foldseek did not establish that mammalian CWH43 is a sphingomyelinase, NOCT-like nuclease, TDP2-like phosphodiesterase, EEP-family enzyme, ENPP-related enzyme, or any other specific enzymatic class. Instead, it defined candidate comparator classes requiring orthogonal structural support and control-based evaluation.

Together, the Foldseek outputs defined two evidence classes. Expected homolog recovery supported query validity and family-context plausibility, whereas non-obvious comparator hits nominated fold-level hypotheses for further evaluation. This distinction motivated the DALI, US-align, TM-align-style pairwise comparison, iCn3D overlay, and control analyses in Fig. 3, which tested the robustness and specificity of the D3/core structural-neighborhood signal. Expanded source-table support for expected family-context recovery and non-obvious comparator nomination is provided in Supplementary Figs. S2 and S3.

**Figure 1.**
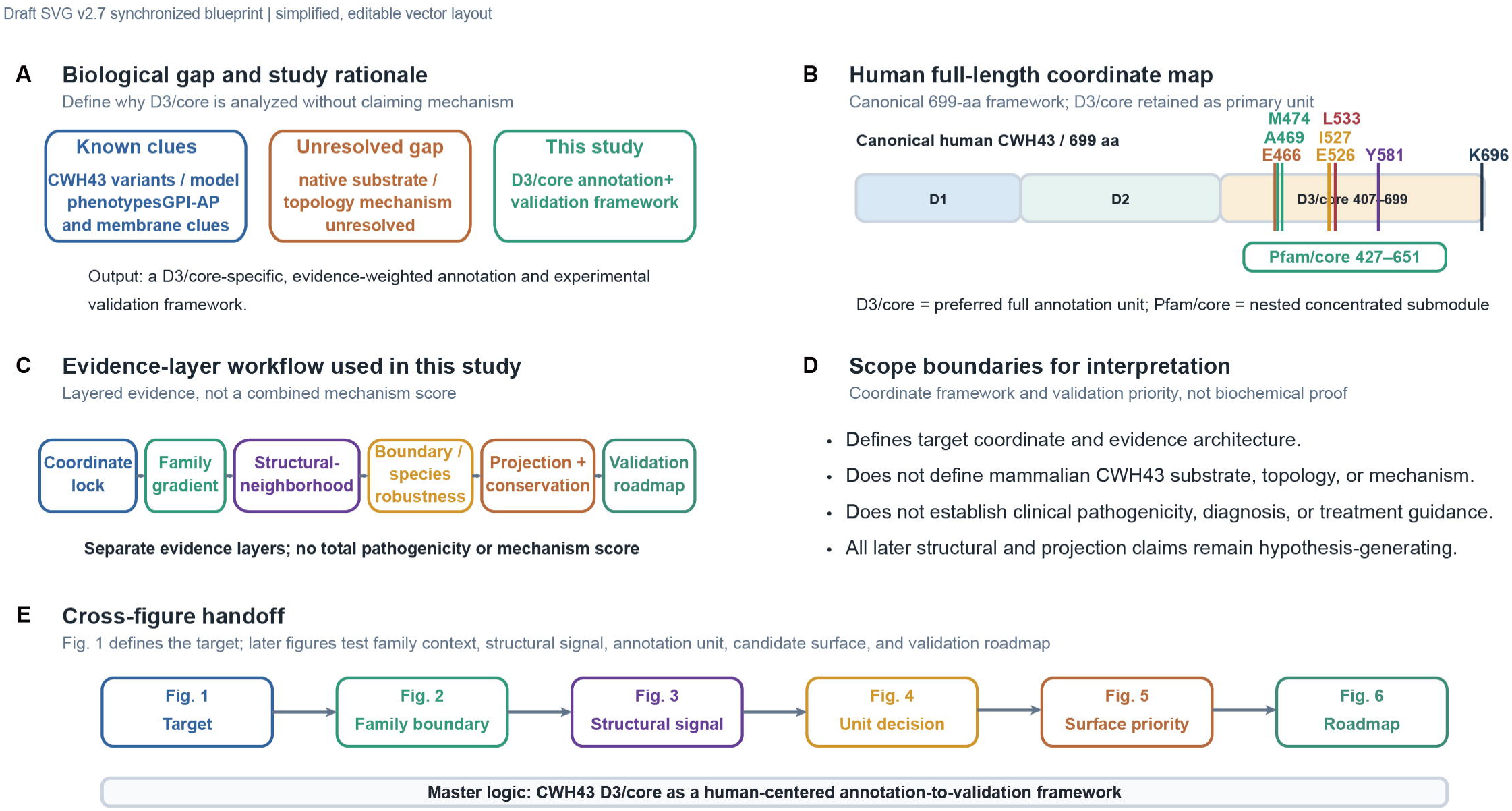
Human-centered CWH43 D3/core annotation framework. a, Clinical relevance and biological uncertainty motivating the study. CWH43 is implicated in NPH/iNPH contexts, motivating a human-centered D3/core annotation-to-validation framework that connects clinical relevance, recurrent genetic evidence, and unresolved mammalian biology. b, Human full-length coordinate map. The canonical 699-aa human CWH43 sequence provides the shared coordinate reference system for this study. The operational D1, D2, and D3/core organization is shown together with the nested Pfam/core support region. Selected D3/core landmarks, including E466, A469, M474, E526, I527, L533, Y581, and K696, are mapped to provide a consistent reference for structural-neighborhood analysis, candidate-surface projection, structural-functional interpretation, and validation planning. D3/core is treated as the boundary-containing intact annotation context, whereas Pfam/core is treated as a nested support layer. c, Evidence workflow used in this study. Sequential evidence layers connect target definition to validation planning: coordinate lock, family-context boundary, structural-neighborhood signal, annotation-unit robustness, topology/orientation context, candidate-surface projection, and structural-functional interpretation/validation roadmap. d, Integrated evidence value. The framework supports a human-centered D3/core coordinate system, integrates family, structural, topology, and validation evidence layers, and prioritizes candidate regions and experiments for follow-up testing. e, Evidence-chain architecture across the study. Six analytical outputs organize CWH43 D3/core annotation from framework definition to validation planning: coordinate framework, Foldseek discovery, structural-neighborhood evidence, annotation-unit robustness, candidate-surface prioritization, and structural-functional interpretation/validation roadmap. Together, these outputs convert CWH43 D3/core annotation into structural-functional hypotheses and experimentally testable priorities.

**Figure 2.**
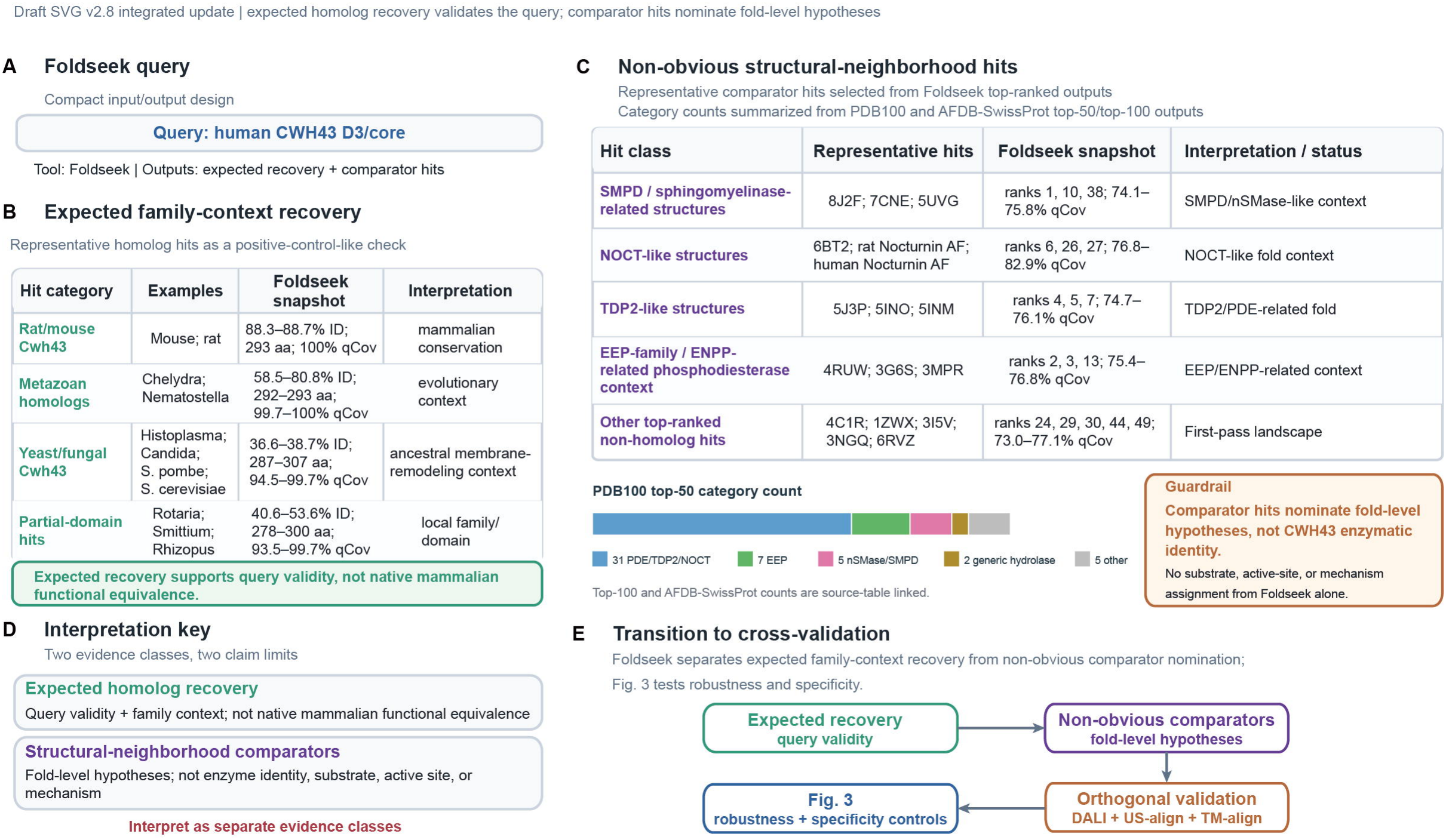
Foldseek identifies family-context recovery and non-obvious structural-neighborhood hits for CWH43 D3/core. a, Compact Foldseek search design. Human CWH43 D3/core was used as the query to recover expected family-context homologs and nominate non-obvious structural-neighborhood comparator hits. b, Expected family-context recovery. Representative rat/mouse Cwh43, metazoan homolog, yeast/fungal Cwh43-related, and partial-domain hits are shown as a positive-control-like validity check for the D3/core query. These hits support query validity and family-context plausibility. c, Non-obvious structural-neighborhood hits. Representative comparator hits were selected from Foldseek top-ranked PDB100 and AFDB-SwissProt outputs. Displayed classes include SMPD/sphingomyelinase-related structures, NOCT-like structures, TDP2-like structures, EEP-family / ENPP-related phosphodiesterase context, and other top-ranked non-homolog hits retained as lower-priority or boundary comparators. Category counts were summarized from PDB100 and AFDB-SwissProt top-50/top-100 Foldseek outputs, with complete source values retained in the Fig. 2 source table. d, Interpretation key separating expected homolog recovery from structural-neighborhood comparator nomination. Homolog recovery supports query validity and family context; comparator hits support fold-level hypothesis generation. e, Decision output and transition to orthogonal structural support by DALI, US-align, TM-align-style pairwise comparison, iCn3D overlay, and control analyses in Fig. 3. qCov, query coverage.

**Figure 3.**
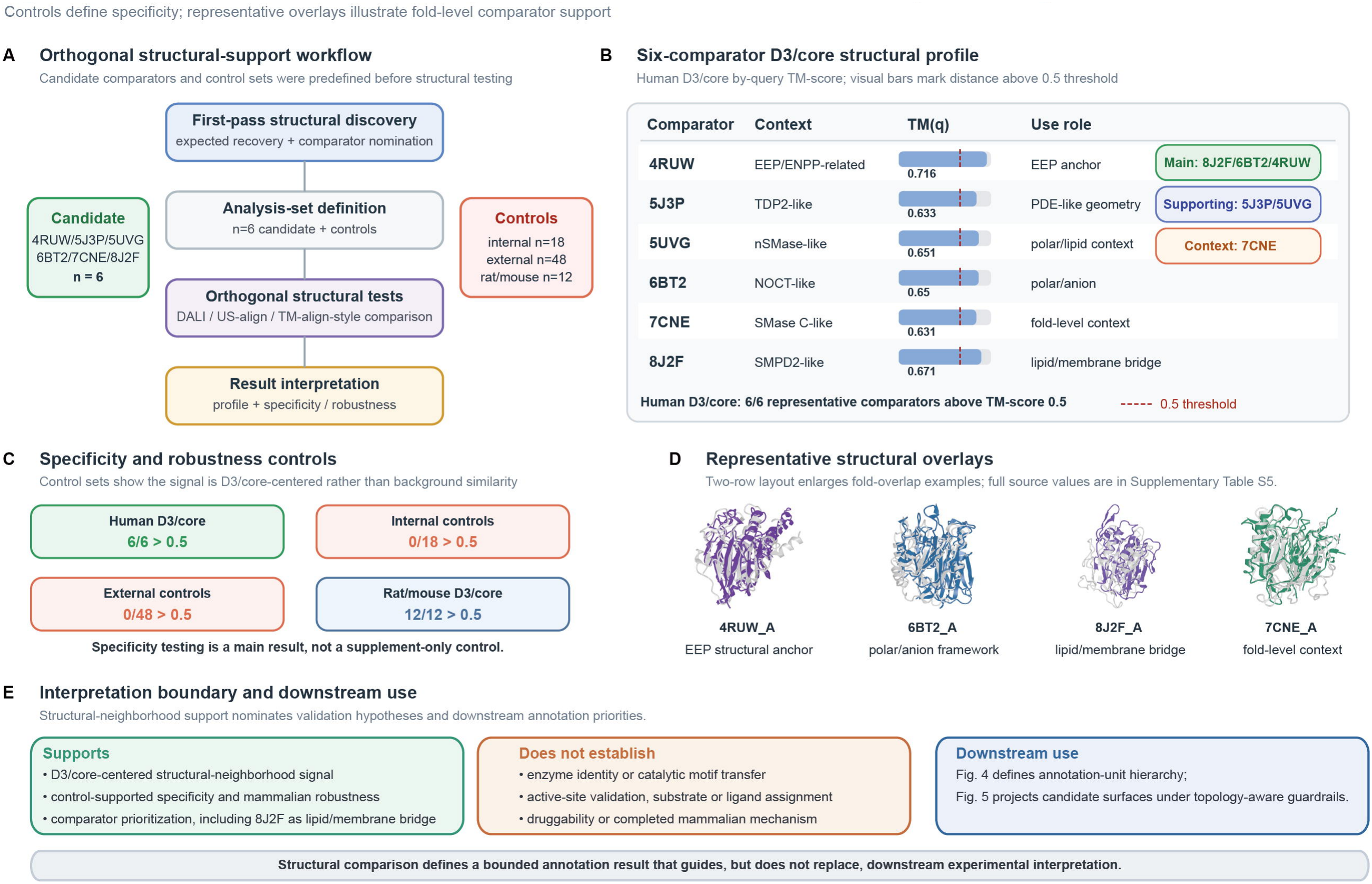
Orthogonal structural and control analyses support a CWH43 D3/core structural-neighborhood signal. a, Orthogonal structural-support workflow. First-pass structural discovery nominated candidate comparator classes through expected family-context recovery and non-obvious structural-neighborhood hits, as summarized in Fig. 2 and Supplementary Table S2. For Fig. 3, candidate comparators and control comparison sets were predefined before orthogonal structural testing. Candidate comparators included 4RUW, 5J3P, 5UVG, 6BT2, 7CNE, and 8J2F (n = 6 pairwise comparisons), whereas control sets included internal non-D3 CWH43 regions, external unrelated proteins, and rat/mouse D3/core comparisons. Internal non-D3 CWH43 controls comprised human D1 (aa 1–190), human D2 (aa 191–406), and an N-terminal regional control, human N293 (aa 1–293), yielding n = 18 comparisons. External unrelated controls comprised eight unrelated soluble/scaffold or membrane-associated proteins tested against the same comparator set, yielding n = 48 comparisons. Rat and mouse D3/core comparisons yielded n = 12 comparisons. DALI, US-align, and TM-align-style pairwise comparison were then used to evaluate robustness, specificity, and mammalian D3/core-level conservation; representative iCn3D overlays were used for visualization. b, Six-comparator D3/core structural profile. Displayed TM-score values indicate by-query pairwise TM-scores, using human CWH43 D3/core as the query-normalization reference. All six representative comparisons exceeded the working threshold of by-query TM-score ≥0.5. Alternative target-normalized or overlay-derived values, where available, are retained in Supplementary Table S5. Comparator use roles were assigned using an evidence-weighted interpretation framework: 4RUW as an EEP structural anchor, 5J3P as a TDP2-like PDE-related geometry comparator, 5UVG as a Ca-associated polar-cleft / lipid-enzyme context comparator, 6BT2 as a polar/anion framework integrator, 7CNE as a fold-level context comparator, and 8J2F as a lipid/membrane bridge comparator. c, Specificity and robustness controls. Human D3/core showed a positive comparator profile, whereas D1/D2/N293 internal non-D3 CWH43 controls and external unrelated controls did not reproduce this signal. Rat and mouse D3/core comparisons supported mammalian D3/core-level robustness. d, Representative structural overlays. Four final overlays illustrate selected comparator roles: 4RUW_A as an EEP structural anchor, 6BT2_A as a polar/anion framework comparator, 8J2F_A as a lipid/membrane bridge comparator, and 7CNE_A as a fold-level context comparator. Full source values and additional comparator metrics are provided in Supplementary Table S5. e, Downstream use. Orthogonal structural-comparison and control analyses support a D3/core-centered structural-neighborhood signal, control-supported specificity, mammalian D3/core-level robustness, representative comparator prioritization, the annotation-unit hierarchy in Fig. 4, and the topology-aware candidate-surface projection in Fig. 5.

### Orthogonal structural and control analyses support a D3/core-centered structural-neighborhood signal

We next asked whether the first-pass structural-neighborhood nominations were supported by an orthogonal, control-tested structural-comparison framework. Before structural testing, we defined a candidate comparator set and three control comparison sets. The candidate comparator set contained six representative structures, 4RUW, 5J3P, 5UVG, 6BT2, 7CNE, and 8J2F, yielding 6 pairwise comparisons against human CWH43 D3/core. The internal non-D3 CWH43 control set comprised two non-D3 domain-like regions, human D1 (aa 1–190) and human D2 (aa 191–406), together with one N-terminal regional control, human N293 (aa 1–293). Each internal non-D3 query was compared with the same six representative comparators, yielding 18 pairwise comparisons in total. The external unrelated control set included eight unrelated soluble/scaffold or membrane-associated proteins tested against the same six comparators, yielding 48 pairwise comparisons. The species-robustness control set included rat and mouse D3/core regions tested against the six comparators, yielding 12 pairwise comparisons. Thus, the predefined Fig. 3 structural-comparison panel comprised 84 pairwise comparisons in total, including candidate, internal-control, external-control, and species-robustness comparisons.

For main-figure structural-comparison summaries, TM-score values were reported using by-query normalization, with the CWH43 query unit being tested used as the normalization reference. A working threshold of by-query TM-score ≥0.5 was used to summarize fold-level structural-neighborhood support. This threshold tested whether a query unit retained a fold-level comparator profile; it was not used as a functional-equivalence or mechanism-assignment threshold.

Using this predefined analysis set and display convention, human CWH43 D3/core showed a reproducible fold-level structural profile across all six representative comparators. The by-query pairwise TM-scores were 0.716 for 4RUW, 0.633 for 5J3P, 0.651 for 5UVG, 0.651 for 6BT2, 0.631 for 7CNE, and 0.671 for 8J2F. All six candidate comparator comparisons exceeded the working TM-score threshold of 0.5 (6/6), supporting a D3/core-centered structural-neighborhood profile rather than a single-comparator match.

Control analyses supported the specificity of this signal. Internal non-D3 CWH43 controls did not reproduce the D3/core comparator profile, with 0 of 18 comparisons exceeding the 0.5 threshold. External unrelated controls similarly failed to reproduce the signal, with 0 of 48 comparisons exceeding the threshold. In contrast, rat and mouse D3/core comparisons retained a D3/core-like comparator profile, with 12 of 12 comparisons exceeding the threshold. These results support a D3/core-centered and mammalian-robust structural-neighborhood signal rather than generic CWH43-region behavior or unrelated structural-background similarity.

Representative structural overlays illustrated selected comparator roles. 4RUW_A and 6BT2_A provided visual examples of EEP-family / metallo-hydrolase-like and NOCT / polar-anion framework comparators, respectively. 7CNE_A was retained as a conservative fold-level sphingomyelinase-like context comparator. 8J2F_A provided a lipid/membrane-associated SMPD2-like bridge comparator, linking the D3/core structural-neighborhood profile in Fig. 3 to the topology-aware lipid/membrane-context projection pursued in Fig. 5. Overlay-derived or target-normalized values, where available, were retained in Supplementary Table S5 and were not mixed with the by-query main-figure display values.

**Figure 4.**
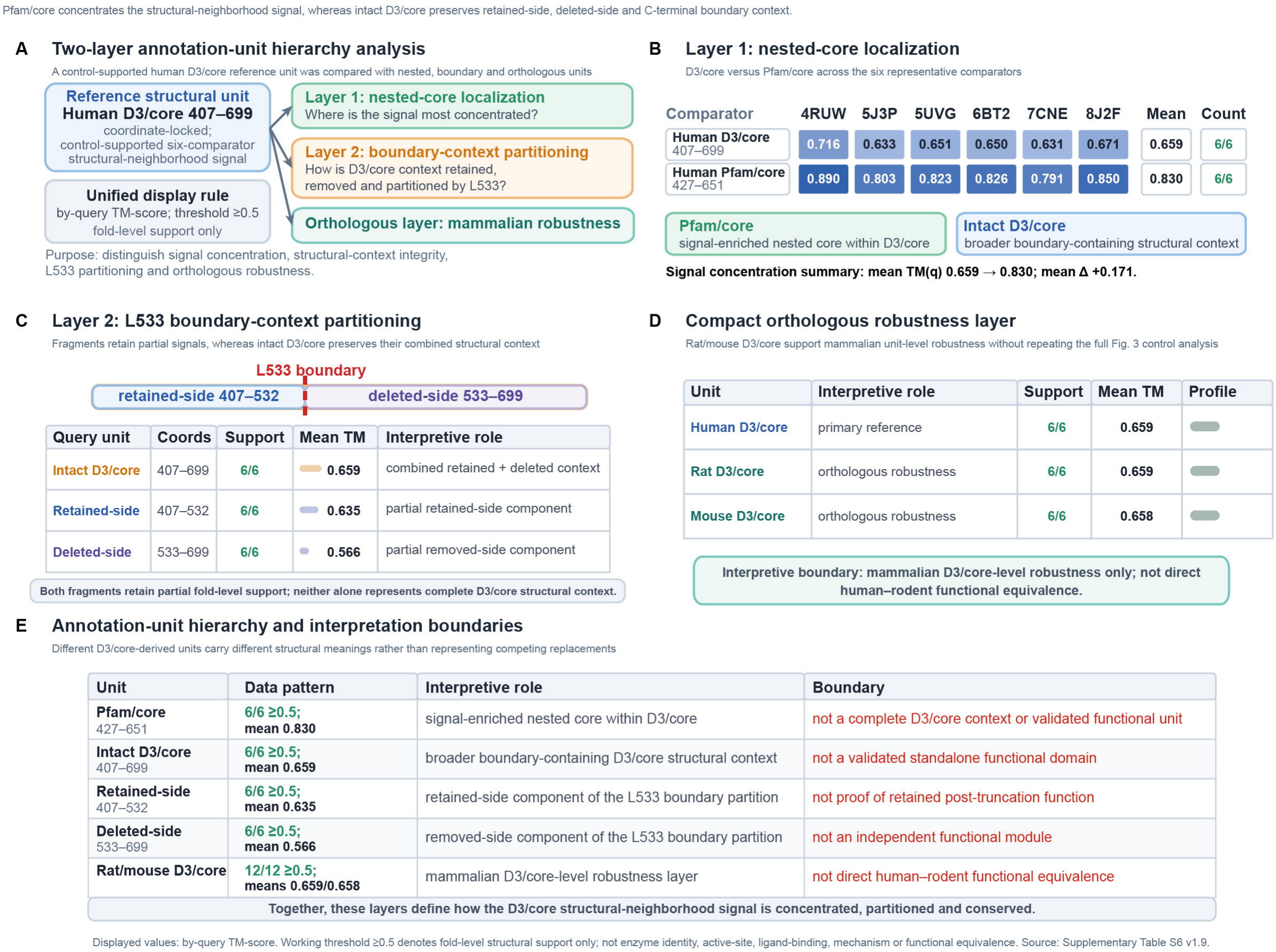
Nested-core and boundary analyses define an annotation-unit hierarchy within CWH43 D3/core. a, Two-layer annotation-unit hierarchy analysis. The reference structural unit is the human D3/core region (aa 407-699), a coordinate-locked region with a control-supported six-comparator structural-neighborhood signal. Fig. 4 compares this reference unit with nested-core, boundary-fragment, and orthologous units using a unified by-query TM-score convention and the working support threshold defined for Fig. 3. b, Nested-core localization. Human D3/core and Pfam/core (aa 427-651) were each compared with the same six representative comparators. Pfam/core showed the highest mean by-query TM-score, indicating that the structural-neighborhood signal is concentrated within this nested interval. c, L533 boundary-context partitioning. Retained-side (aa 407-532) and deleted-side (aa 533-699) fragments each retained partial fold-level support; the two fragments summarize how L533-truncating variants partition the D3/core structural context into retained-side and removed-side components. d, Mammalian D3/core-level robustness. Human, rat, and mouse D3/core comparisons are summarized as a compact orthologous robustness layer. e, Annotation-unit hierarchy. The data define Pfam/core as a signal-enriched nested core, intact D3/core as a broader boundary-containing structural context, retained/deleted fragments as residue-533 boundary-partition components, and rat/mouse D3/core as mammalian robustness support. Unit-level support for the D3/core, Pfam/core, species, and boundary-fragment hierarchy is provided in Supplementary Fig. S6.

**Figure 5.**
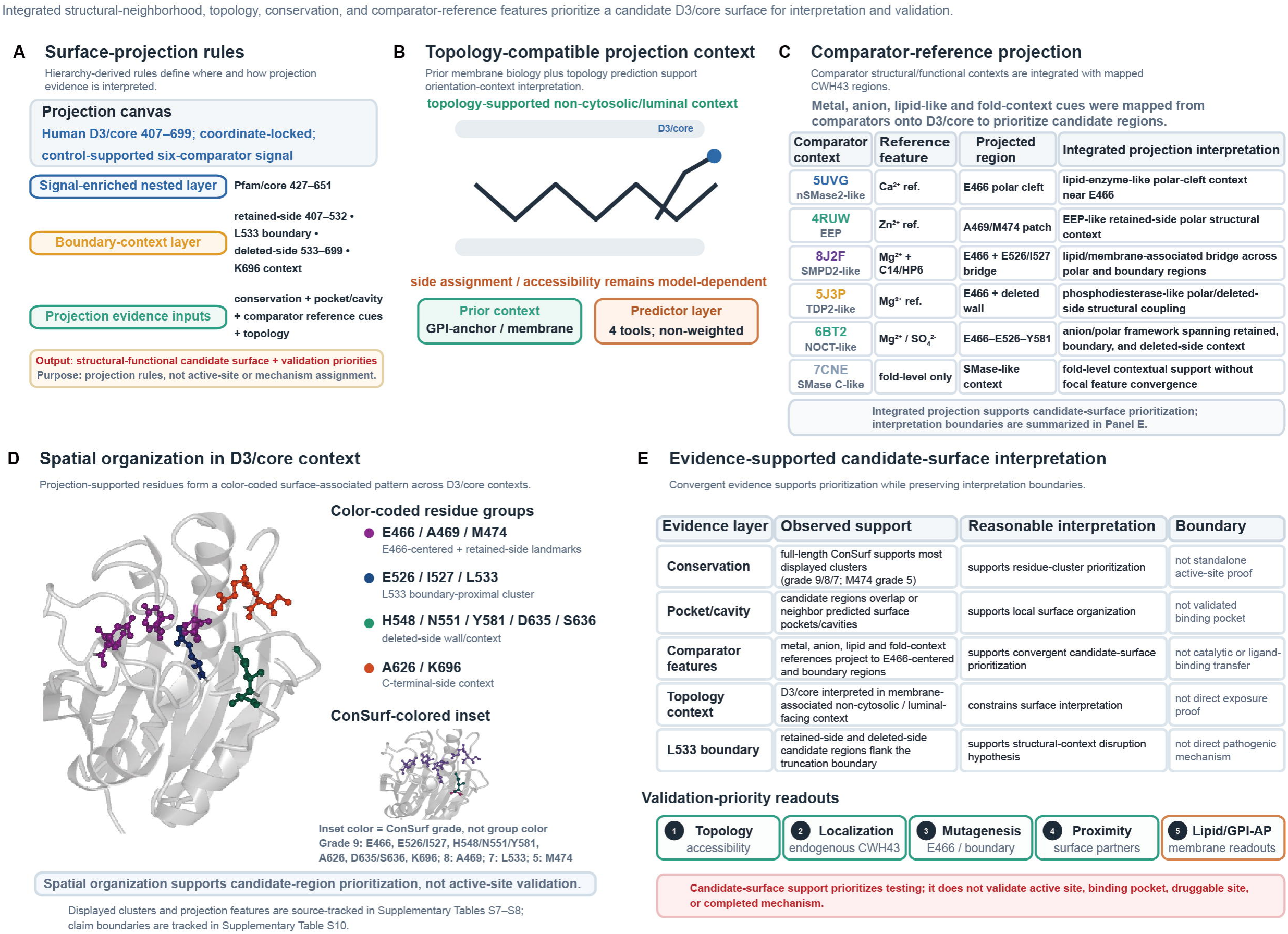
Topology-aware candidate-surface projection within the CWH43 D3/core hierarchy. a, Surface-projection rules. The D3/core hierarchy was converted into projection rules for candidate-surface mapping. Human D3/core (aa 407–699) was treated as the projection canvas, Pfam/core (aa 427–651) as the signal-enriched nested interval, and retained-side, L533-boundary, deleted-side, and C-terminal contexts as boundary-interpretation layers. Projection inputs included conservation, pocket/cavity prediction, comparator reference cues, and topology context. b, Topology-compatible projection context. Prior studies and protein annotations place CWH43/Cwh43 in a membrane-associated GPI-anchor lipid-remodeling and membrane-targeting context. DeepTMHMM, TOPCONS, Phobius, and TMHMM were used as complementary topology predictors to provide an orientation layer for D3/core candidate-surface projection. Outputs were integrated qualitatively as a non-weighted topology layer. This panel provides membrane-associated orientation context for D3/core candidate-surface interpretation; the depicted non-cytosolic/luminal orientation is a working prediction, not an experimentally established side assignment. c, Comparator-reference feature projection. Comparator-derived metal, anion, lipid-like, and fold-context cues were mapped onto CWH43 D3/core and interpreted together with each comparator’s structural and functional context to prioritize candidate regions. The table summarizes the comparator context, reference cue, projected CWH43 region, and integrated projection interpretation. The anion referenced for 6BT2 is sulfate (SO₄²⁻). These projections prioritize candidate regions for downstream validation. d, Spatial organization of projected candidate residues in the CWH43 D3/core structural context. The main image shows a zoomed/cropped D3/core structural view used to visualize projection-supported candidate residues within the broader D3/core framework. In the main view, residue colors indicate projection-defined candidate groups rather than conservation grades: E466/A469/M474 mark the E466-centered and retained-side cluster; E526/I527/L533 define the L533 boundary-proximal cluster; H548/N551/Y581/D635/S636 represent the deleted-side wall or coupling context; and A626/K696 provide C-terminal-side context. The inset shows a separate ConSurf-colored conservation view of the corresponding structural region. Inset colors follow the full-length human CWH43 ConSurf 1–9 conservation scale and are independent of the main-view residue-group colors. Residue-level grades include E466, E526/I527, H548/N551/Y581, A626, D635/S636, and K696 at grade 9; A469 at grade 8; L533 at grade 7; and M474 at grade 5. Residue identities and spatial positions, rather than color matching, link the main candidate-residue view to the conservation inset. Residue-level conservation annotations are provided in Supplementary Table S7. e, Evidence-supported candidate-surface interpretation. Convergent evidence layers, including full-length ConSurf conservation, pocket/cavity prediction, comparator-reference projection, topology context, and L533 boundary organization, support a structural-functionally interpretable, validation-prioritized candidate surface. This surface is intended to guide experimental testing, including topology/accessibility, localization, candidate-surface mutagenesis, proximity or interaction analysis, and lipid/GPI-anchored protein readouts.

To clarify downstream comparator use, we applied an evidence-weighted comparator-use matrix. This matrix did not rank comparators by TM-score alone. Instead, it integrated global fold similarity, DALI/Pfam-core relevance, metal/anion/ligand projection convergence, biological-context relevance, and interpretive/guardrail utility. In this integrated-use framework, 8J2F was prioritized as the strongest lipid/membrane bridge comparator, 6BT2 as a polar/anion framework integrator, and 4RUW as an EEP-family structural anchor, whereas 5J3P, 5UVG, and 7CNE provided supporting or context-specific comparator roles. This ranking was used to prioritize interpretation and validation planning, not to assign mechanism probability.

Together, these analyses support a control-tested CWH43 D3/core structural-neighborhood signal and define representative comparator roles for downstream annotation. The signal supports fold-level comparator prioritization and candidate-region selection, not assignment of enzyme identity, substrate specificity, ligand binding, druggability, pathogenicity, or a completed mammalian mechanism. Expanded control-group summaries and representative pairwise structural metrics are provided in Supplementary Figs. S4 and S5.

### Nested-core and boundary analyses define an annotation-unit hierarchy within CWH43 D3/core

After establishing a control-supported six-comparator structural-neighborhood signal for the human CWH43 D3/core region, we next examined how this signal was distributed across nested, boundary, and orthologous annotation units. All Fig. 4 comparisons used the same by-query TM-score convention and working support threshold defined for Fig. 3, with by-query TM-score >=0.5 used only as a fold-level structural-neighborhood support summary. The analysis was organized to define an intra-D3/core annotation hierarchy, not to select a highest-scoring unit or assign biochemical function.

In the nested-core analysis, human Pfam/core (aa 427-651) showed higher by-query TM-scores than intact human D3/core (aa 407-699) across all six representative comparators. Intact D3/core showed fold-level support across all six comparators, with by-query TM-scores of 0.716 for 4RUW, 0.633 for 5J3P, 0.651 for 5UVG, 0.651 for 6BT2, 0.631 for 7CNE, and 0.671 for 8J2F, yielding 6 of 6 comparisons above threshold and a mean by-query TM-score of 0.659. Pfam/core also exceeded the threshold for all six comparators and showed higher by-query TM-scores, with values of 0.890, 0.803, 0.823, 0.826, 0.791, and 0.850 for the same comparator order, yielding a mean by-query TM-score of 0.830. These results indicate that the most concentrated structural-neighborhood signal resides within the nested Pfam/core interval, whereas intact D3/core preserves the broader retained-side, L533-boundary, deleted-side, and C-terminal structural context.

Boundary-fragment analyses provided structural context for the L533 truncation. The retained-side fragment upstream of L533 (aa 407-532) retained fold-level support across all six comparators, with a mean by-query TM-score of 0.635. The deleted-side fragment removed by L533-truncating variants (aa 533-699) also retained fold-level support across all six comparators, with a lower mean by-query TM-score of 0.566. These two fragments each preserved partial fold-level support, but neither alone represented the complete D3/core structural context. In this framework, L533-truncating variants partition the D3/core structural context into retained-side and removed-side components, providing a structural basis for their potential functional impact while avoiding claims that either fragment is an independent functional module or that retained-side function is sufficient after truncation.

Orthologous rat and mouse D3/core comparisons were retained as a compact mammalian robustness layer within the Fig. 4 hierarchy. Rat D3/core and mouse D3/core each retained six-comparator fold-level support, with 6 of 6 comparisons meeting the by-query TM-score >=0.5 threshold and mean by-query TM-scores of 0.659 and 0.658, respectively. These results support mammalian D3/core-level robustness of the annotation hierarchy, while human CWH43 remains the primary coordinate framework and rodent support is not interpreted as direct functional equivalence.

Together, these analyses define a data-based annotation-unit hierarchy within CWH43 D3/core. Pfam/core marks the signal-enriched nested core; intact D3/core represents the broader boundary-containing structural context; retained-side and deleted-side fragments define residue-533 boundary-partition components; and rat/mouse D3/core comparisons provide orthologous robustness support. This hierarchy provides the structural basis for candidate-surface projection and for interpreting L533 truncation as a boundary-partitioning event in Fig. 6. Unit-level support for the D3/core, Pfam/core, species, and boundary-fragment hierarchy is provided in Supplementary Fig. S6.

**Figure 6.**
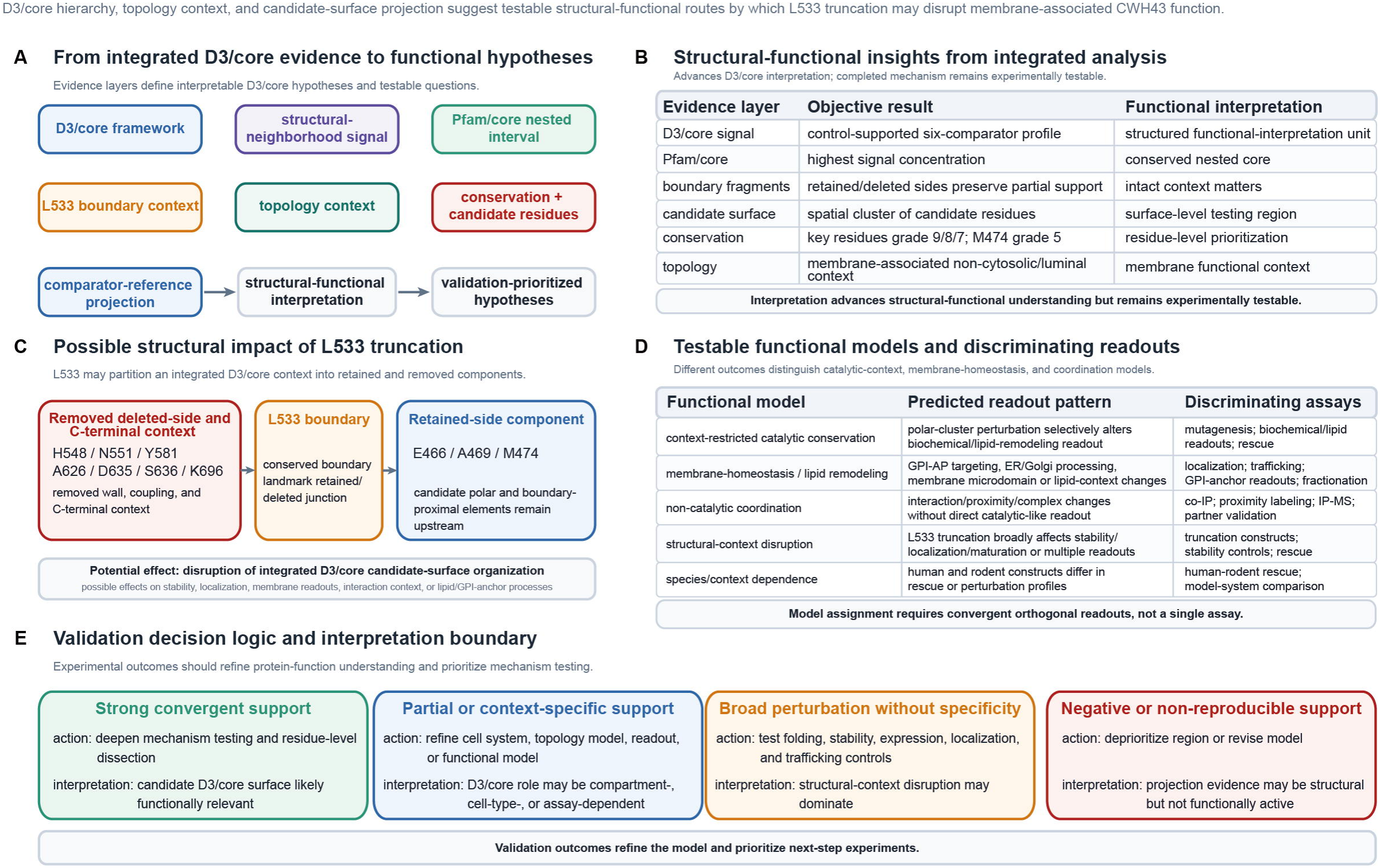
Integrated structural-functional interpretation and validation roadmap for CWH43 D3/core. a, Integrated D3/core evidence to functional hypotheses. The roadmap integrates the human-centered D3/core framework, control-supported structural-neighborhood signal, signal-enriched Pfam/core nested interval, L533 boundary context, membrane-associated topology context, conservation-supported candidate residues, and comparator-reference projection. These layers define a structural-functional interpretation framework and validation-prioritized hypotheses. b, Structural-functional insights from the integrated analysis. D3/core is interpreted as a structured functional-interpretation unit, Pfam/core as a signal-enriched nested core, retained/deleted fragments as partial boundary-partition components, candidate-surface clusters as surface-level testing regions, conservation as residue-level prioritization support, and topology as predicted membrane-associated orientation context, without establishing a specific membrane-side assignment. These insights provide the basis for model-discriminating validation. c, Possible structural impact of L533 truncation. L533 truncation is interpreted as a boundary-partitioning event that separates retained-side candidate elements from removed deleted-side and C-terminal context. This provides a structural-functional hypothesis for L533 impact. d, Testable functional models and discriminating readouts. Potential models include context-restricted catalytic conservation, membrane-homeostasis or lipid-remodeling support, non-catalytic coordination, structural-context disruption, and species/context dependence. Model assignment is linked to convergent orthogonal readouts. e, Validation decision logic. Strong convergent support would justify deeper mechanism testing, partial support would motivate model refinement, broad nonspecific perturbation would require stability and trafficking controls, and negative or non-reproducible support would justify deprioritization or revision. The framework advances structural-functional interpretation and prioritizes validation.

### Topology-aware candidate-surface projection prioritizes a D3/core surface for structural-functional interpretation and validation

Using the annotation-unit hierarchy defined above, we next converted the D3/core framework into surface-projection rules. In this analysis, human D3/core (aa 407–699) provided the projection canvas, Pfam/core (aa 427–651) marked the signal-enriched nested interval, and the retained-side, L533-boundary, deleted-side, and C-terminal contexts defined the structural regions in which projection evidence was interpreted. Projection inputs included conservation, pocket/cavity prediction, comparator-derived reference cues, and topology context.

Prior CWH43/Cwh43 biology and protein annotations place the protein in a membrane-associated GPI-anchor lipid-remodeling and membrane-targeting context. We therefore used DeepTMHMM, TOPCONS, Phobius, and TMHMM as complementary, non-weighted topology predictors to provide an orientation-context layer for candidate-surface interpretation, rather than to newly establish membrane association or residue-level accessibility. The integrated topology interpretation supported a membrane-associated D3/core projection context, while exact side assignment, exposure, accessibility, and interaction availability remain experimental questions.

Comparator-reference projection integrated structural features and functional-context cues from the six representative comparators with their mapped CWH43 D3/core regions. Ca2+-associated, Zn2+-associated, Mg2+-associated, sulfate/anion-associated, lipid-like, and fold-level reference cues from 5UVG, 4RUW, 8J2F, 5J3P, 6BT2, and 7CNE converged on E466-centered, retained-side, boundary-proximal, and deleted-side candidate regions. This projection analysis was used to prioritize candidate surface regions, not to transfer catalytic identity, metal binding, ligand binding, substrate specificity, or enzymatic mechanism to CWH43.

Structure-based visualization then showed that projection-supported residues form a spatially organized pattern in a zoomed D3/core structural context rather than isolated single-residue signals. In the main structure view, colors denote projection-defined residue groups, including the E466-centered/retained-side cluster (E466/A469/M474), the L533 boundary-proximal cluster (E526/I527/L533), the deleted-side wall or coupling context (H548/N551/Y581/D635/S636), and the C-terminal-side context (A626/K696). The accompanying ConSurf-colored inset uses the full-length human CWH43 ConSurf 1–699 conservation scale rather than the main-view projection-group colors. Full-length ConSurf analysis showed grade-9 conservation at E466, E526/I527, H548/N551/Y581, A626, D635/S636, and K696, grade-8 conservation at A469, grade-7 conservation at L533, and intermediate grade-5 conservation at M474.

Together, these evidence layers support a topology-aware candidate surface within the CWH43 D3/core hierarchy. This surface provides a structural-functionally interpretable and validation-prioritized region for topology/accessibility testing, endogenous localization, candidate-surface mutagenesis, proximity or interaction assays, lipid/GPI-anchored protein readouts, and rescue experiments. Candidate-surface support prioritizes validation targets rather than assigning active-site identity, ligand binding, substrate specificity, druggability, or a completed mammalian function. Residue-level source support for the E466-neighborhood candidate-surface projection is provided in Supplementary Fig. S7.

### Integrated structural-functional interpretation and validation roadmap for CWH43 D3/core

The preceding analyses do more than define validation priorities. Together, they provide an integrated structural-functional interpretation of CWH43 D3/core: a control-supported D3/core structural-neighborhood signal, a signal-enriched Pfam/core nested interval, a boundary-containing D3/core context, and a topology-aware candidate surface enriched for conserved candidate residues. We therefore organized Fig. 6 to summarize what these analyses suggest about D3/core function, how L533 truncation may disrupt this context, and how these interpretations can be tested experimentally.

The integrated evidence supports the interpretation that D3/core is a structured functional-interpretation unit rather than an arbitrary C-terminal interval. Pfam/core marks a signal-enriched nested interval, whereas intact D3/core preserves the broader retained-side, L533-boundary, deleted-side, and C-terminal context. The topology-aware candidate-surface analysis further suggests that E466-centered, boundary-proximal, deleted-side, and C-terminal residue groups form a spatially organized candidate region within a membrane-associated interpretive context. These results advance D3/core functional interpretation but remain below the level of completed biochemical mechanism.

L533 truncation can therefore be interpreted as a boundary-partitioning event. The retained-side component preserves E466/A469/M474 and E526/I527 candidate elements upstream of the truncation, whereas the removed deleted-side and C-terminal context includes H548/N551/Y581, A626, D635/S636, and K696. This provides a structural-functional hypothesis for how L533 truncation may disrupt integrated D3/core organization and thereby affect stability, localization, membrane-associated readouts, interaction context, or lipid/GPI-anchor-related processes. This interpretation is mechanistically informative but remains a hypothesis requiring experimental validation.

Finally, the roadmap separates experimentally testable functional models. Context-restricted catalytic conservation would be supported by selective effects of polar-cluster perturbation on specific biochemical or lipid-remodeling-associated readouts. A membrane-homeostasis or lipid-remodeling-support model would be supported by changes in GPI-anchored protein targeting, ER/Golgi processing, membrane microdomain localization, or lipid-context readouts. A non-catalytic coordination model would be supported by interaction, proximity, localization, or protein-network changes without direct catalytic-like evidence. Broad disruption by L533 truncation would support structural-context disruption, whereas divergent human and rodent rescue behavior would indicate species or cellular-context dependence.

Together, Fig. 6 advances an integrated structural-functional interpretation of CWH43 D3/core and converts it into a validation roadmap. The framework prioritizes residues, regions, assays, and model-discriminating readouts while leaving mechanism assignment to future experimental testing. An expanded model-discriminating validation matrix is provided in Supplementary Fig. S8.

## Discussion

### Principal findings and central advance

This study advances CWH43 D3/core from an incompletely interpreted C-terminal region to a control-supported structural-functional annotation unit. The central advance is the identification of a reproducible D3/core structural-neighborhood signal: human D3/core was threshold-positive across all six representative comparators, internal non-D3 CWH43 and external unrelated controls were uniformly negative, and rat/mouse D3/core retained the same comparator profile. Together with the signal-enriched Pfam/core interval, residue-533 boundary context, and topology-aware candidate surface, these data nominate D3/core as a membrane-associated module for functional validation.

Several features make this interpretation stronger than a single-tool structural prediction. Foldseek first separated expected CWH43 family-context recovery from non-obvious comparator nomination. Orthogonal structural and control analyses then showed that the D3/core six-comparator profile was retained by human, rat, and mouse D3/core regions, but not by internal non-D3 CWH43 regions or external unrelated proteins. This control structure is the main methodological strength of the study because it separates a D3/core-centered structural-neighborhood signal from generic CWH43-region behavior or background structural similarity.

### Possible biological functions of D3/core

The integrated evidence is most consistent with D3/core functioning within a membrane-associated lipid/GPI-anchor-related context. Yeast Cwh43 biology, mammalian GPI-anchor remodeling literature, membrane-topology predictions, and comparator-reference projections all place the candidate D3/core surface in a membrane-system interpretive framework. The convergence of comparator-derived polar, anion, metal, and lipid-context cues on an E466-neighborhood candidate surface makes a lipid/membrane-associated functional model the most parsimonious current interpretation, while leaving the exact biochemical role to be tested.

The structural-neighborhood data also keep a context-restricted catalytic-like model open. D3/core showed fold-level relationships to phosphodiesterase/TDP2/NOCT-like, EEP-family / ENPP-related, and SMPD/nSMase-like contexts, and comparator-reference features converged on conserved candidate regions. However, motif-completeness and projection analyses support only partial local or cluster-level correspondence. Catalytic-like potential should therefore be treated as a testable model rather than as an assigned function.

A non-catalytic coordination model remains an important alternative. D3/core may act as a membrane-associated surface that helps organize localization, stability, topology-dependent accessibility, proximity to partner proteins, or lipid-context sensing without directly catalyzing a substrate. This model would be supported if future experiments identify localization, interactome, trafficking, or GPI-anchored protein effects without corresponding biochemical evidence for direct catalysis.

### Implications of residue-533 boundary partitioning

The residue-533 truncation is best interpreted as a boundary-partitioning event within intact D3/core. The retained-side component preserves upstream candidate elements, whereas the deleted-side and C-terminal context removes multiple conserved residues and candidate regions. This interpretation reframes L533-truncating variants as disruptions of an integrated D3/core structural context rather than simple terminal-tail shortening. Functionally, such disruption could affect D3/core stability, membrane-associated orientation, ER/Golgi localization, interaction networks, lipid/GPI-anchor-related readouts, or rescue behavior.

This interpretation also clarifies why intact D3/core remains the preferred annotation canvas even though Pfam/core concentrates the structural-neighborhood signal. Pfam/core provides the strongest nested structural signal, but intact D3/core preserves the retained-side, L533-boundary, deleted-side, and C-terminal relationships needed to interpret truncation, candidate-surface organization, and validation design. The higher query-normalized TM-scores of Pfam/core should also be interpreted in light of its shorter query length and selected structural boundaries. Thus, Pfam/core and D3/core serve complementary rather than competing roles.

### Limitations and validation priorities

Several limitations define the current evidence boundary. First, the study is based on predicted structural models, structural-search outputs, pairwise alignment metrics, topology prediction, conservation, and candidate pocket/cavity analyses; it does not include new biochemical, cellular, or in vivo validation of D3/core function. Second, structural-neighborhood similarity is not equivalent to enzyme identity, substrate identity, active-site chemistry, ligand binding, or druggability. Third, topology predictions provide orientation context but do not establish exact membrane topology, side assignment, residue-level exposure, accessibility, or interaction availability. Fourth, disease relevance is used to motivate functional annotation, but the present framework does not provide clinical pathogenicity classification, penetrance estimation, treatment guidance, or direct disease-mechanism proof.

The most informative next experiments should discriminate between models rather than simply add more assays. Selective disruption of conserved candidate-surface residues combined with lipid/GPI-anchor-related readouts would test context-restricted catalytic-like or membrane-homeostasis models. Endogenous localization, topology/accessibility mapping, ER/Golgi trafficking assays, and GPI-anchored protein surface-readouts would test membrane-associated functional models. Proximity labeling, co-immunoprecipitation, or interaction proteomics would test non-catalytic coordination. Human and rodent rescue comparisons would address species or cellular-context dependence. These experiments would determine whether D3/core primarily acts through catalytic-like chemistry, membrane-homeostasis support, coordination of protein/lipid context, or broader structural stability and trafficking effects.

## Conclusion

In summary, the present work nominates human CWH43 D3/core as a control-supported, membrane-associated structural-functional module for functional validation. It provides a data-supported explanation for L533 boundary disruption, prioritizes an E466-neighborhood candidate surface, and organizes model-discriminating experiments for future testing. The framework advances understanding of CWH43 D3/core while leaving biochemical mechanism, clinical actionability, and therapeutic inference unresolved.

## Materials and methods

### Sequence retrieval, coordinate framework, and D3/core definition

Human CWH43 (699 aa) was used as the primary coordinate reference. The operational structural units were D1 (aa 1–190), D2 (aa 191–406), and D3/core (aa 407–699), rather than experimentally established membrane-topology domains. The Pfam/core interval was defined as residues 427–651 and treated as a signal-enriched nested core within the broader D3/core hierarchy.

Human, rat, and mouse CWH43/Cwh43 sequences were aligned using MAFFT and Clustal Omega during coordinate-locking and cross-species residue mapping [34,35]. Domain and family annotations were reviewed using InterPro/Pfam resources [36]. These annotations supported the D3/core and Pfam/core framework, with UniProt records used to cross-check accession, organism, and protein-annotation information [48].

### Predicted structural resources and preprocessing

Predicted CWH43 structural models were retrieved from AlphaFold-related structural resources and used as hypothesis-generating structural models [26–28]. Human CWH43 was used as the primary structural reference for the current human-centered annotation workflow. Rat and mouse Cwh43 structures were used as cross-species robustness resources rather than as replacements for the human coordinate framework. AlphaFold-derived models were treated as predicted structural resources, not experimentally determined structures.

Structural files were inspected and prepared for region-level analyses of full-length CWH43, D3/core, Pfam/core, retained-side and deleted-side fragments, and selected comparator-aligned regions. Residue numbering was checked against the coordinate-locked sequence framework before downstream structural search, alignment, projection, visualization, or source-table assembly.

### Foldseek structural-neighborhood search and hit categorization

Foldseek was used for first-pass structural-neighborhood discovery using human CWH43 D3/core as the structural query [30]. Searches were evaluated against PDB100 and AFDB-SwissProt outputs [27–30]. The analysis was designed to answer two related but distinct questions: whether the D3/core query recovers expected CWH43-family context, and whether it nominates non-obvious structural-neighborhood comparators for downstream orthogonal testing.

Expected recovery hits were grouped into rat/mouse Cwh43, broader metazoan homologs, yeast/fungal Cwh43-related proteins, and partial-domain hits. This layer was interpreted as a positive-control-like query-validity check. Non-obvious structural-neighborhood hits were grouped into manually curated interpretive classes, including SMPD / sphingomyelinase-related structures, NOCT-like structures, TDP2-like structures, EEP-family / ENPP-related phosphodiesterase context, and other top-ranked non-homolog hits. Category summaries were calculated from top-50 and top-100 hit sets, and representative hits were selected for figure display and source-table documentation.

Foldseek outputs were interpreted as either family-context recovery or structural-neighborhood comparator nomination. Homolog or family-context recovery supported query validity and evolutionary context, whereas remote comparator hits nominated fold-level hypotheses for orthogonal testing. Functional assignment, substrate inference, and active-site interpretation were reserved for future experimental validation.

### Orthogonal structural-comparison analyses and control design

DALI, US-align, TM-align-style pairwise comparisons, and representative iCn3D overlays were used to evaluate the Foldseek-nominated D3/core structural-neighborhood signal [31–33,47]. DALI was used primarily for database-level structural-neighborhood searches and hit-class landscape evaluation. US-align and TM-align-style comparisons were used for predefined pairwise comparisons, internal and external control testing, cross-species D3/core robustness analysis, boundary-fragment analysis, and representative comparator evaluation. TM-score, RMSD, aligned length, and coverage-related metrics were interpreted as fold-level structural-comparison metrics.

Boundary-fragment comparisons using retained-side and deleted-side fragments were used to evaluate how residue-533 truncation partitions the broader D3/core structural context into retained-side and removed-side components.

For main-figure summaries, pairwise TM-scores were normalized by the length of the query unit, with TM-score ≥0.5 used as a working threshold for fold-level structural-neighborhood support, not functional equivalence. This convention was used for the human D3/core comparator profile in Fig. 3 and for D3/core, Pfam/core, retained-side, deleted-side, and rat/mouse D3/core annotation-unit hierarchy comparisons in Fig. 4.

### Integrated comparator-use ranking

An evidence-weighted comparator-use matrix was generated to clarify how representative comparator structures should be used in downstream interpretation and validation planning. This ranking was not a pure TM-score ranking and was not interpreted as a mechanism-probability score. The integrated score combined five evidence dimensions: global fold similarity, DALI/Pfam-core relevance, metal/anion/ligand projection convergence, biological-context relevance, and interpretive/guardrail utility. In the working scoring rubric, these dimensions were weighted as follows: 0.30 for global fold similarity, 0.20 for DALI/Pfam-core relevance, 0.25 for projection convergence, 0.15 for biological-context relevance, and 0.10 for interpretive/guardrail utility.

The integrated comparator-use ranking was used to assign comparator roles rather than enzyme identities. For example, 8J2F was treated as a lipid/membrane-associated bridge comparator because it combined fold-level SMPD-like resemblance with lipid/membrane biological context and projection utility. 6BT2 was treated as a polar/anion framework integrator, and 4RUW was treated as an EEP-family structural anchor. These labels supported interpretation and validation design, not CWH43 enzyme-class assignment.

### Multiple sequence alignment and conservation analysis

Multiple sequence alignment was used to support cross-species coordinate locking and residue-level landmark comparison. MAFFT and Clustal Omega were used for alignment construction and cross-checking [34,35]. Conservation support for Fig. 5 was derived from precomputed ConSurf output generated for full-length human CWH43 (aa 1–699) during the structural-annotation workflow [37]. In the present analysis, this existing residue-level ConSurf output was used as a conservation-support layer for candidate-surface prioritization rather than as a new standalone evolutionary analysis. ConSurf grades range from 1 to 9, with higher values indicating stronger conservation. Residue-level grades and annotations for Fig. 5 candidate residues are provided in Supplementary Table S7.

### Membrane topology and orientation-context analysis

CWH43/Cwh43 was analyzed within an established membrane-associated biological context based on prior yeast and mammalian studies of Cwh43/CWH43 in GPI-anchor lipid remodeling and GPI-anchored protein membrane targeting, together with protein annotations supporting a predicted membrane-associated architecture [11–25]. Membrane-topology context was further assessed using DeepTMHMM, TOPCONS, Phobius, and TMHMM [38–42]. These complementary predictors represented deep-learning-based, consensus-based, combined signal-peptide/topology, and classical HMM-based prediction strategies. Outputs were integrated qualitatively as a non-weighted topology-orientation layer to support membrane-associated architecture and D3/core candidate-surface interpretation.

Comparator orientation and reference-feature context was summarized from source-checked structural or literature information for nSMase-like, SMPD-like, ENPP/NPP-like, NOCT-like, TDP2-like, and related structural-neighborhood proteins. Metal, anion, lipid-like, and fold-context cues from comparators were used as reference features for candidate-region projection and prioritization, with functional transfer evaluated through the separate motif-completeness audit.

### Candidate pocket, cavity, projection, and motif-completeness analyses

Candidate pocket and cavity features were evaluated using PrankWeb/P2Rank and DoGSiteScorer [43–46]. These analyses were combined with ConSurf conservation, hotspot mapping, structural-neighborhood intervals, and comparator-derived projections to nominate candidate D3/core surface regions for experimental testing. Residue clusters were interpreted at the patch or surface level to reduce single-residue overinterpretation. Candidate clusters included the E466-associated patch, A469/M474 retained patch, E526/I527 boundary cluster, and deleted-wall context.

Full mmCIF files with HETATM records retained were parsed for selected comparator structures, including 5UVG, 4RUW, 8J2F, 5J3P, 6BT2, and 7CNE. Native metal, anion, sulfate, lipid-like, or ligand-associated features were summarized in their comparator contexts and projected as reference features within aligned structural frames. Projection distances and nearest-residue assignments were interpreted as spatial correspondence or compatibility within an aligned structural framework, not as docking results, binding predictions, or experimentally observed CWH43-bound species.

A catalytic-motif completeness audit was performed to compare source-checked native comparator catalytic or metal/anion-associated site features with projected CWH43 clusters. Completeness calls distinguished complete motif transfer, partial local or cluster-level correspondence, and no functional-site projection. This audit was used to evaluate whether hydrolase-like or phosphodiesterase-like catalytic hypotheses should be treated as completed mechanisms or as testable possibilities.

### Integrated structural-functional roadmap construction and interpretive guardrails

Evidence layers were integrated into a qualitative structural-functional interpretation and validation roadmap. The roadmap considered coordinate support, family-context boundary, Foldseek comparator nomination, DALI/US-align/TM-align structural-neighborhood support, control behavior, intact-unit robustness, topology context, conservation support, candidate-surface projection, L533 boundary partitioning, motif-completeness status, biological plausibility, unresolved uncertainty, and experimental discriminability. Candidate validation dimensions included endogenous expression and localization, topology/accessibility, candidate-region mutagenesis, lipid and membrane-domain readouts, GPI/GPI-anchored protein trafficking readouts, rescue assays, interactome or proximity-labeling analyses, human-rodent model comparison, and biochemical testing where appropriate.

All conclusions were filtered through can-say/cannot-say interpretive rules. The analysis supports a human-centered D3/core annotation framework, Foldseek-based comparator nomination, control-supported structural-neighborhood evidence, intact-unit prioritization, candidate-surface nomination, a structural-functional hypothesis for L533 boundary disruption, and a validation roadmap. It does not establish native substrate identity, catalytic residues, active-site chemistry, ligand binding, druggability, membrane-side exposure, clinical pathogenicity, therapeutic utility, or a completed mammalian CWH43 biochemical mechanism.

### Structural visualization, figure assembly, and source-data tracking

Representative structural overlays were generated using structure-viewing and pairwise alignment outputs and were assembled into editable figure panels [47]. Figure preparation followed a simplified-description plus data-strengthened-support principle: each figure was designed to show data sources, main results, interpretation, significance, and boundaries without replacing the accompanying Results text. Main numerical claims were linked to source tables, including Foldseek category summaries, structural-comparison metrics, control matrices, integrated comparator-use scores, projection matrices, and validation-roadmap source tables.

### Ethics statement

This study used publicly available databases, public structural resources, and computational analyses. It did not involve recruitment of human participants, collection of human biospecimens, animal experiments, or access to identifiable private human data. Ethical approval and consent to participate were not required for this study. Previously published human and animal studies discussed for background or interpretation were conducted under the approvals reported in the original publications.

### Use of artificial intelligence-assisted tools

During manuscript preparation, the authors used large language model-based tools, including ChatGPT and Claude, for guidance on publicly available structural and sequence-analysis tools, language editing, figure-legend harmonization, source-file organization, and consistency checks. These tools were not used to generate primary scientific data or make unsupervised scientific conclusions. All scientific content, analyses, and interpretations were reviewed and verified by the authors, who take full responsibility for the final manuscript.

### Reproducibility

All analyses described in this study rely on publicly available databases, public web servers, archived tool outputs, user-generated structural-alignment outputs, and predefined computational tools. Source model files, structural-search outputs, topology-prediction outputs, conservation outputs, pocket/cavity outputs, comparator-reference projection files, figure source files, and final file-provenance records are summarized in the supplementary tables, especially Supplementary Tables S11 and S12, with corresponding access dates, versions, job identifiers, or provenance notes where available.

### Interpretive boundaries

All computational and public-resource analyses were interpreted within predefined boundaries. Foldseek, DALI, US-align, TM-align-style comparisons, and iCn3D overlays were treated as structural-neighborhood and visualization support layers, not as evidence for enzymatic identity or biochemical mechanism. DeepTMHMM, TOPCONS, Phobius, and TMHMM were treated as non-weighted topology-orientation support layers, not as proof of exact topology, side assignment, residue-level exposure, or accessibility. ConSurf, PrankWeb/P2Rank, DoGSiteScorer, and comparator-reference projections were treated as candidate-surface prioritization layers, not as active-site, ligand-binding, substrate-specificity, druggability, clinical-actionability, or completed-mechanism evidence. The framework supports structural-functional interpretation and validation prioritization, not clinical pathogenicity classification or treatment guidance.

## Data availability

Summary and source data supporting the main findings of this study are included in this article and its supplementary information files. Source data were obtained from publicly available resources, including AlphaFold-related structural resources, RCSB PDB, UniProt, InterPro/Pfam, Foldseek, DALI, TM-align, US-align, DeepTMHMM, TOPCONS, Phobius, TMHMM, ConSurf, PrankWeb/P2Rank, and DoGSiteScorer. Accession information, access dates, tool versions, run/export dates, analysis-derived summaries, and file-provenance details are provided in the supplementary tables. Additional analysis-derived intermediate files and figure source materials are available from the corresponding authors upon reasonable request.

## Code availability

No new custom software was developed for this study. Analysis and figure-assembly scripts used to organize data, summarize structural-comparison outputs, perform source-table integration, and generate publication-style figures are not publicly available but may be made available to qualified researchers upon reasonable request from the corresponding authors.

## Acknowledgements

We thank the members of our research group for helpful discussions and technical or organizational support during this study.

## Author contributions

J.W., Y.L., Z.Y., H.C., and D.Y. conceived and designed the study. J.W., Y.L., and Z.Y. performed computational analyses, data integration, source-file organization, figure preparation, and manuscript revision.

Z.W. and Y.C. contributed to data collection, analysis support, source-data checking, and manuscript discussion. H.C. and D.Y. supervised the work and acquired funding. J.W., Y.L., Z.Y., H.C., and D.Y. wrote and revised the manuscript. All authors reviewed, edited, and approved the final manuscript.

## Supplementary information

Supplementary Tables S1-S12 and Supplementary Figures S1-S8 provide source-data traceability and reproducibility support for the main text, including coordinate definition, Foldseek family-context recovery and structural-neighborhood hit summaries, predefined control comparisons, pairwise comparator metrics, annotation-unit hierarchy and boundary-fragment analyses, candidate-surface residues, comparator-reference projection features, validation-priority matrices, claim-evidence consistency mapping, tool reproducibility, and file provenance.

Supplementary Figures S1-S8 are synchronized with the main figures as follows: S1 supports the Fig. 1 coordinate/topology/provenance framework; S2 supports Fig. 2B expected family-context recovery; S3 supports Fig. 2C structural-neighborhood comparator nomination; S4 supports Fig. 3 control and robustness summaries; S5 supports Fig. 3 representative pairwise comparator metrics; S6 supports Fig. 4 annotation-unit hierarchy; S7 supports Fig. 5 E466-neighborhood candidate-surface source layers; and S8 supports the Fig. 6 expanded evidence-linked validation roadmap.

---

**Supplementary Figure S1.** Expanded coordinate and topology-support framework for human CWH43 D3/core. a, Human CWH43 coordinate framework showing the 699-amino-acid full-length protein, the operational D1-D3 architecture, the D3/core interval, the nested Pfam/core interval, and key variant or candidate residues used in the current analysis, including I292, A469, L533, A626, and K696. b, Nested support-layer framework within D3/core. Human D3/core is used as the primary annotation unit, Pfam/core is retained as a compact nested structural-support layer, and rat/mouse D3/core comparisons are used as mammalian robustness support within the human-centered framework. c, Topology-consensus summary. Multiple topology predictors support interpretation of CWH43 as a membrane-system protein. The final-transmembrane-adjacent/downstream C-terminal context and outside/non-cytosolic orientation shown represent working predictions; exact membrane-side assignment and residue accessibility remain unresolved. d, Source and provenance structure. Full predictor-level topology outputs, tool versions, source files, coordinate records, and QC notes are retained in Supplementary Table S11. Together, these panels support the coordinate, nested-unit, topology-context, and provenance framework used in Fig. 1.

**Supplementary Figure S2.** Expanded source-table support for expected Foldseek family-context recovery. a, Source-table grouping rule for expected family-context recovery summarized in Fig. 2B. Foldseek outputs were organized into expected-recovery categories, including rat/mouse Cwh43 ortholog recovery, broader metazoan homologs, yeast/fungal Cwh43-related proteins, and partial-domain or local family-domain hits. b, Expanded expected-recovery metrics. Representative examples are retained in Supplementary Table S2A, whereas the figure displays category-level metric ranges including sequence identity, alignment length, query coverage, and target coverage. c, Similarity and coverage support gradient across expected-recovery classes. Mammalian orthologs show the strongest expected-recovery support, broader metazoan and yeast/fungal Cwh43-related records provide family-context support, and partial-domain hits provide local or incomplete support. Similarity decreases with evolutionary distance, whereas query coverage remains generally high; target coverage varies with homolog type and partial-domain composition. d, Query-validity support and transferability context. Expected family-context recovery supports query validity and family-context plausibility for the Foldseek analysis and frames subsequent structural-neighborhood testing.

**Supplementary Figure S3.** Expanded source support for structural-neighborhood comparator nomination. a, Retrieval and filtering logic used to separate expected family-context recovery from non-obvious structural-neighborhood hits. Expected homolog/family recovery was first separated, after which recurrent non-obvious hit classes were retained for comparator nomination. b, Recurrent non-obvious hit-class distribution. The main panel summarizes the PDB100 top-50 class distribution, with broader PDB100 top-100 and AFDB-SwissProt summaries retained as inset or table-referenced support. c, Representative comparator nominations tested in Fig. 3. Comparator candidates were selected from recurrent structural-neighborhood classes, including EEP-family/ENPP-related phosphodiesterase context, NOCT/TDP2-like phosphodiesterase-related context, and SMPD/nSMase-like or sphingomyelinase-related fold context. d, Comparator-nomination transition to orthogonal testing. Source-table recurrence supports comparator nomination and prioritization, whereas orthogonal structural and control-supported testing is provided in Fig. 3 and Supplementary Figs. S4 and S5.

**Supplementary Figure S4.** Expanded control and robustness support for D3/core structural-neighborhood testing. a, Group-level by-query TM-score pass/fail summary across the primary D3/core query, internal controls, external unrelated controls, mammalian orthologs, and boundary fragments. Human D3/core showed 6/6 threshold-positive comparator tests. b, Specificity and background-control summary. Internal non-D3 CWH43 controls showed 0/18 threshold-positive tests, and external unrelated structural controls showed 0/48 threshold-positive tests, supporting specificity of the D3/core-centered signal. c, Mammalian D3/core robustness support. Rat and mouse D3/core queries showed 12/12 threshold-positive tests across the comparator set, supporting conservation of the D3/core structural-neighborhood signal across mammalian orthologs. d, Boundary-fragment support. Retained-side and deleted-side fragments each showed threshold-positive partial/substructure support. Together, these controls support a D3/core-centered, control-supported, mammalian-robust structural-neighborhood signal.

**Supplementary Figure S5.** Expanded pairwise structural metrics for representative comparators. a, Ranked pairwise comparator metrics for representative structures used in Fig. 3. Comparators are shown with by-query TM-score, display/source TM-score where applicable, RMSD, aligned length, sequence identity, and structural-context annotations. b, Reporting rule and source/display values. By-query TM-score is used for figure-level ranking and cross-panel consistency, whereas source-specific display values are retained where applicable to preserve provenance. c, Comparator role map. Representative comparators cover EEP-family/ENPP-related phosphodiesterase context, NOCT/TDP2-like phosphodiesterase-related context, and SMPD/nSMase-like or sphingomyelinase-related fold context. d, Summary. These pairwise metrics support fold-level comparator prioritization and structural-neighborhood interpretation.

**Supplementary Figure S6.** Expanded annotation-unit hierarchy supporting the D3/core framework. a, Nested annotation units within CWH43 D3/core. Human D3/core, Pfam/core, retained-side fragment, deleted-side fragment, and rat/mouse D3/core units are shown relative to the L533 truncation boundary and the broader C-terminal structural context. b, Unit-level comparator-testing summary. Human D3/core, human Pfam/core, retained-side and deleted-side fragments, and rat/mouse D3/core units are summarized by threshold-positive comparator counts and mean by-query TM-score values. c, Functional interpretation of different annotation units. Pfam/core provides the strongest compact structural signal, intact human D3/core preserves the L533 boundary, retained/deleted structural context, C-terminal variant region, and mammalian robustness layer, rat/mouse D3/core supports mammalian robustness, and retained/deleted fragments provide boundary-fragment support. d, Hierarchy conclusion. Pfam/core strengthens the compact structural-neighborhood signal, and intact human D3/core remains the primary human-centered annotation unit for downstream interpretation.

**Supplementary Figure S7.** Residue-level source support for Fig. 5 candidate-surface projection. a, Prior D3/core anchor and current candidate-surface question. The residue-533 structural framework provides a prior D3/core truncation-boundary anchor, whereas the current Story3 analysis asks which human D3/core surface region should be prioritized for functional validation. b, Candidate residue-cluster map. Residue groups include the E466/A469/M474 retained-side candidate patch, the E526/I527/L533 boundary-proximal cluster, deleted-side or C-terminal-side cavity-wall context including H548, N551, Y581, D635, and S636, and additional C-terminal-side validation context including A626 and K696. c, Conservation and pocket/cavity support. Cluster-level conservation, predicted pocket/cavity membership, and structural-context annotations are summarized for the candidate-surface region; A626 provides high-conservation support, whereas K696 is retained as C-terminal contextual information. d, Comparator-projected polar/metal/anion cues. Representative comparator-derived cues from 5UVG, 4RUW, 8J2F, 5J3P, 6BT2, and 7CNE are mapped as structural-neighborhood support layers for the E466-neighborhood candidate surface. e, Integrated candidate-surface prioritization. Current source layers converge on an E466-neighborhood candidate surface within human CWH43 D3/core. This prioritization identifies a candidate surface for functional testing. Prior residue-533 structural evidence is used as a D3/core boundary anchor.

**Supplementary Figure S8.** Expanded evidence-linked validation roadmap supporting Fig. 6. a, Evidence inputs linked to validation axes. Current D3/core structural-neighborhood evidence, topology-supported membrane context, E466-neighborhood candidate-surface prioritization, residue-533 truncation-boundary support, and mammalian D3/core robustness are linked to corresponding validation axes. b, Model-discrimination matrix. Candidate readouts are organized to distinguish context-restricted catalytic-like potential, membrane-homeostasis or cargo-support models, and non-catalytic coordination or complex-assembly models. c, Prioritized validation ladder. Suggested validation proceeds from product-status and localization assessment to WT/L533 rescue, E466-neighborhood or A626-context testing, lipid/GPI/cargo readouts, interactome or proximity-labeling analyses, and cell-context or human-rodent comparison. d, Outcome interpretation logic. Different experimental outcomes are mapped to model refinement, including transcript/product loss, residual truncated-protein instability or mislocalization, candidate-surface functional effects, lipid/cargo readout changes, interaction-network disruption, and context/species dependence. The roadmap guides model-discriminating functional testing and outcome interpretation.

**Supplementary Table S1.** Coordinate framework, sequence/resource definitions, and reference inputs for CWH43 D3/core analyses. This table provides the coordinate-locked CWH43/Cwh43 sequence and structural-reference framework used across the study, including species, reference identifiers, full-length and regional intervals, D3/core and Pfam/core definitions, key residues, source inputs, and provenance notes. Supplementary Table S1 supports reproducible coordinate mapping and resource definition.

**Supplementary Table S2.** Foldseek family-context recovery and structural-neighborhood hit summaries for CWH43 D3/core. This table provides the source data supporting Fig. 2. The first section summarizes representative expected family-context recovery hits, including rat/mouse Cwh43, metazoan homologs, yeast/fungal Cwh43-related proteins, and partial-domain or local family/domain hits. These records support the positive-control-like recovery shown in Fig. 2b. The second section summarizes representative non-obvious structural-neighborhood comparator hits selected from Foldseek top-ranked PDB100 and AFDB-SwissProt outputs, including SMPD/sphingomyelinase-related structures, NOCT-like structures, TDP2-like structures, EEP-family / ENPP-related phosphodiesterase context, and other top-ranked non-homolog hits. The third section provides category-level counts from PDB100 and AFDB-SwissProt top-50/top-100 Foldseek outputs.

**Supplementary Table S3.** Expanded DALI/Foldseek structural-neighborhood source table. This table provides expanded structural-neighborhood source support for the transition from Foldseek-based comparator nomination to the candidate-comparator context tested in Fig. 3. It summarizes DALI/Foldseek hit classes, representative structures, chain-level annotations, and source metrics used to contextualize the structural-neighborhood signal.

**Supplementary Table S4.** Complete predefined structural-control comparison source table. This table provides the complete source data for the predefined Fig. 3 control-comparison framework, including internal non-D3 CWH43 controls, external unrelated controls, and orthologous rat/mouse D3/core robustness comparisons. Selected orthologous robustness summaries may be referenced in Fig. 4, while the complete control matrix and provenance remain in Supplementary Table S4.

**Supplementary Table S5.** Pairwise comparator structural-metric source table. This table provides pairwise structural-comparison metrics for the six representative comparators used in Fig. 3. Main-figure by-query TM-score display values are separated from target-normalized TM-scores where available, as well as overlay-derived RMSD, alignment length, sequence identity, and visualization/source metrics.

**Supplementary Table S6.** Annotation-unit hierarchy and boundary-context source table. This table provides source data for the Fig. 4 annotation-unit hierarchy and boundary-context analysis. It reports by-query TM-score values, threshold status, support counts, mean by-query TM-scores, interpretive roles, and source provenance for intact human D3/core, human Pfam/core, retained-side and deleted-side L533 boundary fragments, and compact rat/mouse D3/core robustness summaries. Complete predefined control-comparison provenance remains in Supplementary Table S4 where applicable.

**Supplementary Table S7.** Candidate D3/core surface residue and full-length ConSurf support table. This table provides residue- and cluster-level source data for Fig. 5 candidate-surface interpretation, including coordinate context, retained/deleted relation, full-length human CWH43 ConSurf grade, conservation category, pocket/cavity membership, projection support, and Fig. 5 display group/color. The table distinguishes main-view projection-defined residue groups from the ConSurf-colored inset, where colors indicate conservation grades.

**Supplementary Table S8.** Comparator-reference projection-feature source table. This table provides the source data for Fig. 5 comparator-reference feature projection, including comparator context, metal/anion/lipid-like/fold-context reference cues, mapped CWH43 D3/core regions, projection basis, and integrated projection interpretation.

**Supplementary Table S9.** Integrated structural-functional interpretation and validation-priority/model-discrimination matrix. This table provides the source matrix for Fig. 6, including integrated D3/core structural-functional insights, the L533 boundary-partitioning hypothesis, candidate residue/region priorities, testable functional models, discriminating validation modules, and expected outcome patterns.

**Supplementary Table S10.** Claim-evidence-consistency validation matrix. This table maps the main manuscript claims to the supporting evidence layer, linked figures, supplementary support, allowed wording, consistency notes, and QC status. For Fig. 6, it distinguishes structural-functional hypotheses and model-discrimination paths from mechanism-testing outcomes that require future experimental validation.

**Supplementary Table S11.** Tool, input, parameter, version, and reproducibility table. This table records computational tools, source inputs, parameter choices, analysis purpose, and reproducibility notes across the structural-neighborhood, topology, conservation, projection, and validation-roadmap workflow. It supports reproducibility and source tracking rather than providing independent biological interpretation.

**Supplementary Table S12.** Figure source-data and file-provenance table. This table records source data and file provenance for main figures, supplementary figures, source tables, generated SVG/PNG previews, figure packages, and manuscript-synchronization outputs. For Fig. 6, it records the integrated structural-functional roadmap SVG, preview PNG, package ZIP, source CSV, and fixed output package used for text synchronization.

