## Supplementary Figures S1-S8 for "Control-supported structural-functional annotation of human CWH43 D3/core nominates a membrane-associated module for functional validation"

### Supplementary Figure S1. Expanded coordinate and topology-support framework for human CWH43 D3/core

v1.6.1 minor polish data-forward source-support revision; supports Fig. 1 and links complete topology provenance to S11

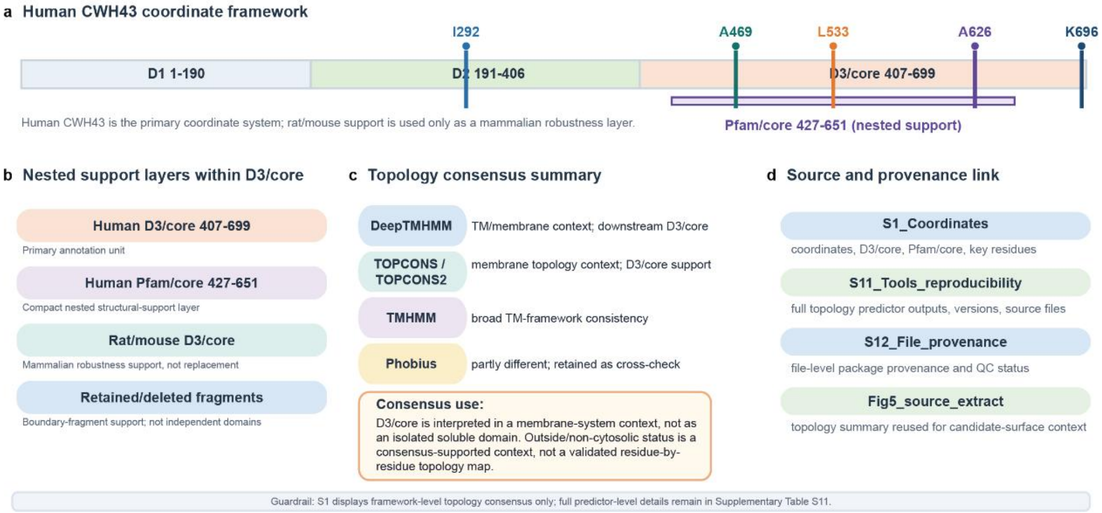

### Supplementary Figure S2. Expanded source-table support for expected Foldseek family-context recovery

v1.6.1 minor polish; supports Fig. 2B only. Non-obvious comparator data are moved to S3.

#### a Source-table grouping rule for expected recovery

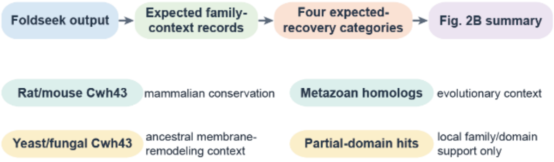



#### b Expanded expected-recovery metrics

| Category | Seq ID % | Align len | qCov % | tCov % |
| --- | --- | --- | --- | --- |
| Rat/mouse | 88.3-88.7 | 293 | 100 | 41.9 |
| Metazoan | 58.5-80.8 | 292-293 | 99.7-100 | 67.2-95.4 |
| Yeast/fungal | 36.6-38.7 | 287-307 | 94.5-99.7 | 28.3-30.5 |
| Partial-domain | 40.6-53.6 | 278-300 | 93.5-99.7 | 27.2-99.3 |

Representative examples are retained in Supplementary Table S2A; figure displays metric ranges only.

#### c Similarity / coverage support gradient across expected-recovery classes

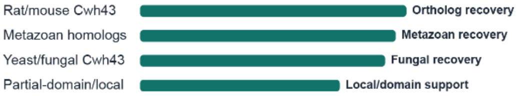



Interpretation: similarity decreases with evolutionary distance, whereas query coverage remains generally high; target coverage varies with homolog type and partial-domain composition.

#### d Query-validity support and transferability boundary

**Supports:** query validity and family-context plausibility for human D3/core Foldseek analysis.

**Does not establish:** native mammalian functional equivalence, substrate identity,

Guardrail: S2 is restricted to Fig. 2B expected recovery. S2B/S2C comparator-nomination content is assigned to S3.

### Supplementary Figure S3. Expanded source support for structural-neighborhood comparator nomination

v1.6.1 minor polish; supports Fig. 2C and transitions to Fig. 3 orthogonal structural testing

#### a Retrieval and filtering logic

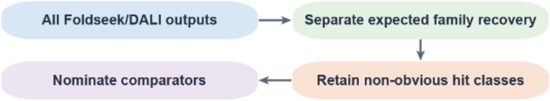


Expected homolog/family recovery is not repeated here; S3 focuses on recurrent non-obvious structural-neighborhood classes after that separation step.

#### b Recurrent non-obvious hit-class distribution

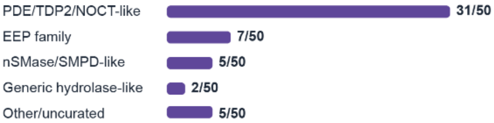


Main display: PDB100 top-50. PDB100 top-100 and AFDB-SwissProt counts are retained as inset/legend/table-reference support.

#### c Representative comparator nominations tested in Fig. 3

| PDB | Class | Nomination rationale |
| --- | --- | --- |
| 4RUW_A | EEP/ENPP-related | metallo-hydrolase-like cleft anchor |
| 5UVG_A | nSMase2-like | Ca-site-associated polar cleft |
| 6BT2_A | NOCT-like PDE | polar/anion framework integrator |
| 5J3P_A | TDP2-like PDE | PDE-like metal geometry |
| 8J2F_A | SMPD/nSMase-like | lipid/membrane bridge comparator |
| 7CNE_A | SMase C fold | fold-level sphingomyelinase-like context |

#### d Comparator nomination boundary

Source-table recurrence supports comparator nomination and prioritization.

Fig. 3/S4/S5 provide orthogonal structural and control-supported testing.

**Not enzyme identity, substrate specificity, active-site transfer, or mechanism proof.**

Guardrail: S3 supports Fig. 2C comparator nomination; S2 supports Fig. 2B expected family-context recovery.

### Supplementary Figure S4. Expanded control and robustness support for D3/core structural-neighborhood testing

v1.6.1 minor polish; supports Fig. 3 with predefined internal, external, species, and boundary-fragment controls

#### a Group-level Mean TM(q) pass/fail summary

| Group | Pass | Mean TM(q) | Interpretation |
| --- | --- | --- | --- |
| Human D3/core | 6/6 | Mean 0.6587 | Positive |
| Internal non-D3 controls | 0/18 | Mean 0.2827 | Negative |
| External unrelated controls | 0/48 | Mean 0.3106 | Negative |
| Rat/mouse D3/core | 12/12 | Mean 0.6585 | Positive |
| Retained-side fragment | 6/6 | Mean 0.6353 | Partial |
| Deleted-side fragment | 6/6 | Mean 0.5663 | Partial |

**Working threshold:**

**TM-score >= 0.5**

Threshold-positive results support fold-level structural-neighborhood similarity only.

#### b Specificity and background controls

| | |
| --- | --- |
| Internal non-D3 CWH43 controls | **0/18** |
| External unrelated controls | **0/48** |
| Human D3/core baseline | **6/6** |

#### c Mammalian D3/core robustness

| | |
| --- | --- |
| **Rat D3/core 407-699** | **6/6** |
| **Mouse D3/core 407-699** | **6/6** |
| **Combined mammalian robustness layer** | **12/12** |

Supports conservation of the D3/core structural-neighborhood profile across mammalian orthologs, not cross-species functional equivalence.

#### d Boundary-fragment support

**Retained-side 407-532**
**6/6, mean 0.6353**

**Deleted-side 533-699**
**6/6, mean 0.5663**

Interpretation: boundary fragments retain partial/substructure support.
Detailed annotation-unit hierarchy is expanded in Supplementary Fig. S6.

Guardrail: controls support specificity and robustness of the structural-neighborhood signal, not experimental functional validation of CWH43.

### Supplementary Figure S5. Expanded pairwise structural metrics for representative comparators

v1.6.1 minor polish; all values filled from v1.19 Supplementary Table S5_Comparator_metrics

#### a Ranked pairwise comparator metrics

| Comp. | TM(q) | TM(display) | RMSD | Align | SeqID |
|---|---|---|---|---|---|
| 4RUW_A | 0.716 | 0.707 | 2.97 | 237 | 0.169 |
| 8J2F_A | 0.671 | 0.671 | 2.38 | 217 | 0.175 |
| 5UVG_A | 0.651 | 0.651 | 2.96 | 219 | 0.137 |
| 6BT2_A | 0.651 | 0.697 | 2.56 | 213 | 0.174 |
| 5J3P_A | 0.633 | 0.633 | 2.51 | 207 | 0.159 |
| 7CNE_A | 0.631 | 0.633 | 3.04 | 216 | 0.176 |

**Ranking rule:**

Rows are ordered by by-query TM-score used for main-figure comparator summaries. Source/overlay display values are retained separately.

#### b Reporting rule and source/display values

**Main ranking:** by-query TM-score

**Provenance:** overlay/source display values retained where applicable

**Do not mix normalization schemes when ranking or interpreting comparator support.**

#### c Comparator role map

- **4RUW_A** EEP/metallo-hydrolase anchor
- **6BT2_A** polar/anion framework integrator
- **8J2F_A** lipid/membrane bridge comparator
- **5UVG_A** Ca-site-associated polar cleft
- **5J3P_A** PDE-like geometry comparator
- **7CNE_A** fold-level SMase-like context

#### d Interpretation boundary

**Supported:** fold-level comparator prioritization and structural-neighborhood interpretation.

**Not supported:** enzyme identity, substrate specificity, ligand transfer, pathogenicity, or completed mechanism.

Guardrail: pairwise metrics quantify fold-level comparator support only; they are not combined into active-site or biochemical-function proof.

### Supplementary Figure S6. Expanded annotation-unit hierarchy supporting the D3/core framework

v1.6.1 minor polish; expands Fig. 4 D3/core, Pfam/core, species, and boundary-fragment hierarchy

#### a Nested annotation units within CWH43 D3/core

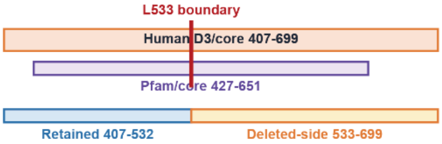



Rat/mouse D3/core units are used as mammalian robustness layers for the same coordinate framework.

#### b Unit-level comparator-testing summary

| Query unit | Pass | Mean TM(q) |
| --- | --- | --- |
| Human D3/core | 6/6 | 0.6587 |
| Human Pfam/core | 6/6 | 0.8303 |
| Retained-side 407-532 | 6/6 | 0.6353 |
| Deleted-side 533-699 | 6/6 | 0.5663 |
| Rat D3/core | 6/6 | 0.6588 |
| Mouse D3/core | 6/6 | 0.6583 |

**Combined rat + mouse:**

**12/12**

All units pass threshold, but they answer different interpretive questions.

#### c Different units answer different questions

| | |
| --- | --- |
| **Pfam/core** | strongest compact structural signal |
| **Intact D3/core** | primary human-centered annotation unit |
| **Rat/mouse D3/core** | mammalian robustness support |
| **Boundary fragments** | retained/deleted partial support |

#### d Hierarchy conclusion

**Pfam/core strengthens compact signal concentration.**

Intact D3/core remains primary because it preserves L533 boundary, retained/deleted context, C-terminal variant region, and mammalian robustness layer.

Guardrail: Pfam/core and boundary fragments are support layers; they do not replace intact human D3/core or define independent functional domains.

### Supplementary Figure S7. Residue-level source support for Fig. 5 candidate-surface projection

v1.6.1 minor polish; MS1 is cited as prior D3/core boundary anchor; variant-taxonomy manuscript is not directly cited

#### a Prior D3/core anchor and current candidate-surface question

**MS1/preprint anchor**
Residue-533 truncation disrupts a D3/core boundary/cavity-bearing context.

**Current Story3**
Prioritize human D3/core candidate surface for functional validation.

#### b Candidate residue-cluster map

**E466/A469/M474**
retained-side candidate patch

**E526/I527/L533**
boundary-proximal cluster

**H548/N551/Y581/D635/S636**
deleted-side/cavity-wall context

**A626/K696**
C-terminal-side validation context

#### c Conservation and pocket/cavity support

| Cluster | ConSurf | Support |
| --- | --- | --- |
| E466 cluster | high | pocket/cavity + projection |
| Boundary cluster | high | boundary-context support |
| Deleted-side wall | mixed-high | removed cavity/coupling context |
| A626/K696 | A626 high; K696 ctx | C-terminal-side context |

Cluster-level summary is displayed in S7; full residue-level source rows remain in S7_Surface_residues.

#### d Comparator-projected polar/metal/anion cues

| Comp. | Reference feature | Projected CWH43 support |
| --- | --- | --- |
| 5UVG | Ca-site-associated cue | toward E466-centered cleft |
| 4RUW | Zn/EEP-like cleft cue | A469/M474 retained patch |
| 8J2F | Mg + lipid-like cue | E466 + I527/E526 boundary |
| 5J3P | Mg/PDE-like cue | E466 + deleted-side wall |
| 6BT2 | Mg + $SO_4$ cue | E466/E526/Y581 triad |
| 7CNE | fold-only SMase-like cue | no metal/anion projection |

Projection cues are qualitative source-layer support, not ligand transfer or active-site assignment.

#### e Integrated candidate-surface prioritization

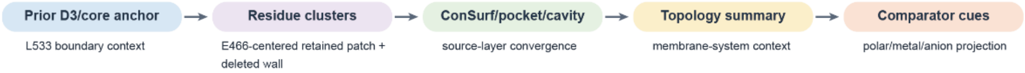



Guardrail: E466-neighborhood is a candidate surface for validation, not a validated active site, ligand-binding site, druggable pocket, or biochemical mechanism.

### Supplementary Figure S8. Expanded evidence-linked validation roadmap supporting Fig. 6

v1.6.1 minor polish; expands Fig. 6 without adding a new clinical, diagnostic, or treatment-guidance framework

#### a Evidence inputs linked to validation axes

| Evidence input | Validation axis |
| --- | --- |
| D3/core signal | expression/localization; D3 perturbation |
| Topology context | localization/topology; accessibility |
| E466 surface | test/rescue; lipid/GPI/cargo |
| L533 anchor | transcript/product; WT vs truncation rescue |
| Mammalian robustness | human-rodent/context comparison |

#### b Model-discrimination matrix

| Readout | Catalytic-like | Membrane homeostasis | Coordination |
| --- | --- | --- | --- |
| Lipid/GPI chemistry | strongest for catalytic-like | broader lipid-domain readout | weak/indirect |
| Cargo/surface trafficking | substrate-linked defect | polarized cargo/domain defect | partner-dependent defect |
| E466 test | surface-specific effect | membrane/cargo effect | interface/complex effect |
| Interactome/IP-MS | enzyme-neighborhood partners | membrane/cargo machinery | strongest support |
| Human-rodent context | conserved if catalytic | context-dependent | partner/context-dependent |

#### c Prioritized validation ladder

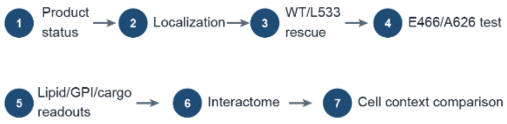


Validation proceeds from product status and localization to rescue, residue testing, membrane readouts, and context-specific mechanisms.

#### d Outcome interpretation logic

| Outcome | Model refinement |
| --- | --- |
| mRNA/protein absent | transcript/product-loss mechanism dominates |
| truncated product unstable/mislocalized | protein-level D3 disruption supported |
| E466 mutation selective effect | candidate surface relevance strengthened |
| lipid weak, interactome strong | coordination model favored |
| human-rodent differences | context/species dependence indicated |

**Roadmap guides functional testing; it is not a completed mechanism, diagnostic framework, treatment strategy, or clinical classification.**

Guardrail: S8 expands Fig. 6 evidence-linked validation logic and does not introduce a separate roadmap or new main-story branch.
